# Structure-based prediction of kinase signalling across evolution

**DOI:** 10.64898/2026.12.10.772706

**Authors:** Souradeep Basu, Michal Zielinski, Yannis Assael, Joseph Curran, Anne Mottram, Natasha Latysheva, Josh Abramson, Charlie Taylor, Andrew Cowie, Akvilė Žemgulytė, Lindsay Willmore, Nigel Leung, Zoi Tsangalidou, Sebastian Nowozin, John Jumper, Demis Hassabis, Paul Nurse, Pushmeet Kohli

**Affiliations:** Google DeepMind, London, UK.; Cell Cycle Laboratory, The Francis Crick Institute, London, UK

## Abstract

Cellular signalling networks enable eukaryotic cells to process information and coordinate decisions. Central to these networks are protein kinases, enzymes that phosphorylate specific substrates to modulate their activity, localisation and interactions in response to stimuli. Mapping kinase–substrate interactions (KSIs) remains challenging because experimental characterisation is laborious. This has left most phosphosites without a known kinase ^1^. Existing predictors rely largely on experimentally derived position-specific scoring matrices ^2^, which assume positional independence within short motifs, cannot score kinases without experimental profiling and lack reliability scores. Here we present AlphaFold Kinome (AFK), an AlphaFold 3-derived architecture ^3^ that predicts KSIs from 3D structural representations. By capturing active-site complementarity and distal selectivity determinants, AFK outperforms peptide-specificity screens and sequence-based deep-learning models in recovering serine/threonine KSIs. Alongside calibrated interaction probabilities, AFK provides site-level trust scores separating high-confidence from uncertain phosphosites. Integrating AFK predictions into agentic analyses can help interpret signalling associations *in vivo*. Cross-species predictions transfer zero-shot across divergent eukaryotes, recovering canonical pathways in fission yeast and identifying unannotated mitotic substrates validated *in vivo*. We release kinome-wide predictions across human and five model organisms in the AlphaFold Protein Structure Database ^4^ for systematic interrogation of eukaryotic signalling.

## Introduction

Protein kinases drive cellular signalling networks by phosphorylating specific residues on substrate proteins to regulate their activity, localisation and interactions ^5–8^. Disruption of these networks underlies many diseases ^9,10^. However, although hundreds of thousands of phosphorylation sites have been identified, over 90% on serine or threonine residues ^11–13^, the responsible kinase is unknown for more than 95% of them ^1^ (Fig. 1a). The wiring of most signalling networks therefore remains unknown, limiting our ability to understand, and therapeutically target, cellular decision-making ^14^.

**Fig. 1.**
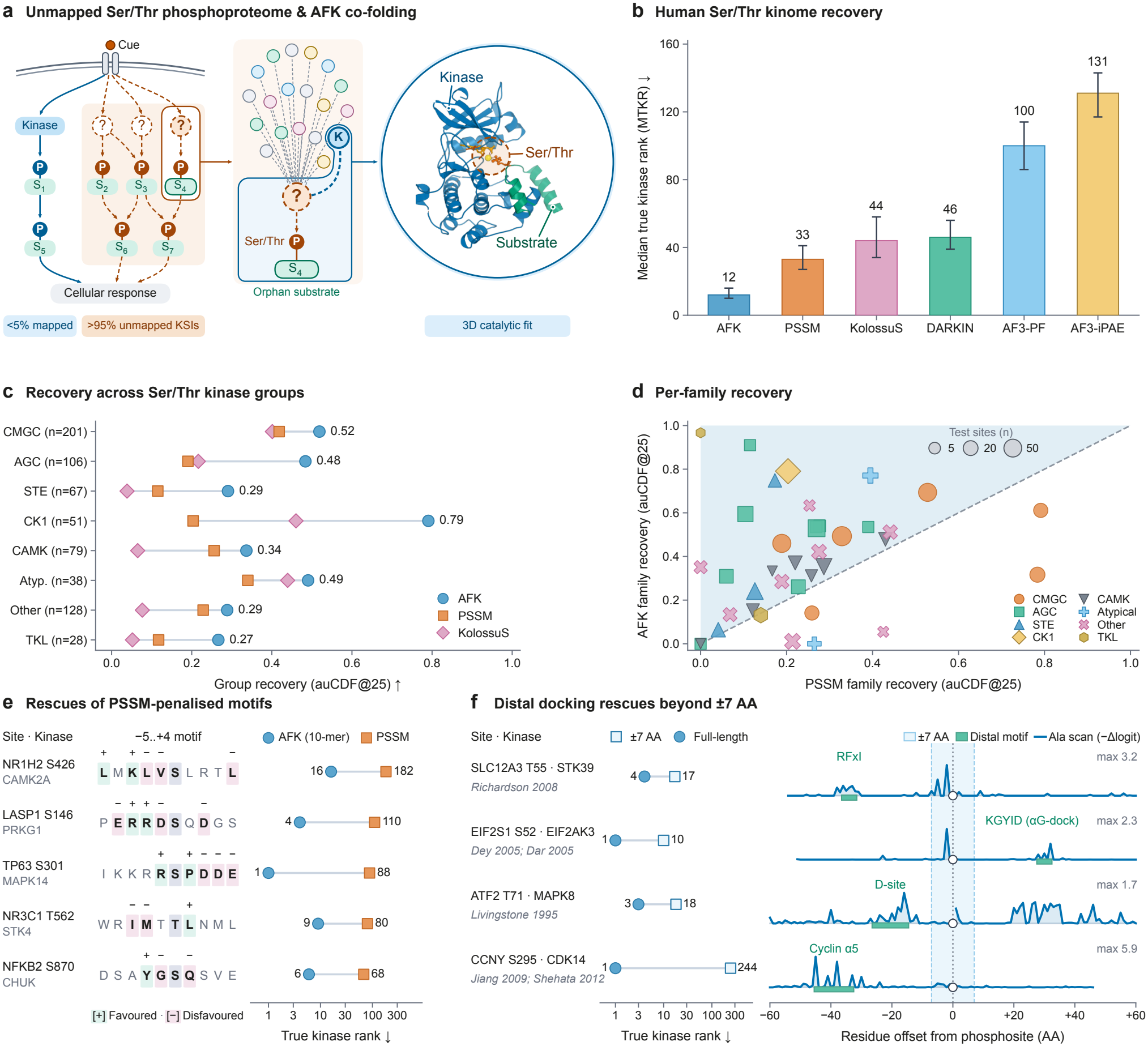
Structure-based prediction of kinase–substrate signalling with AFK. a, Overview of AFK. In cellular signalling pathways (left), *<* 5% of KSIs are mapped whereas *>* 95% lack a known upstream kinase. For an orphan substrate, AFK screens candidate kinases across the kinome and uses 3D representations (right) between the full-length kinase and substrate with the Ser/Thr site in the active site. **b,** Median true-kinase rank (MTKR; lower is better) across held-out human Ser/Thr sites (*n* = 617; *K* = 372 kinases; AF3-PF, frozen-trunk AF3 Pairformer probe; AF3-iPAE, zero-shot AF3 interface predicted aligned error; PSSM 2; error bars, 95% site-bootstrap confidence intervals, *B* = 10, 000). **c,** Per-group recovery (auCDF@25; higher is better) across all eight human Ser/Thr kinase groups for AFK, PSSM and KolossuS (*n*, test sites; Atyp., atypical). **d,** Per-family recovery (auCDF@25) across 38 families for AFK versus PSSM 2. Marker area scales with test-site count. **e,** Rescues of PSSM-penalised motifs on held-out substrates. Flanking residues are shaded by thresholded Kinase Library v1.2.0 PSSM log2 enrichment ([+], favoured, *≥* 0.50; [*−*], disfavoured, *≤ −*0.50; Appendix). AFK is evaluated only on identical peptides without MSAs; (right), AFK versus PSSM ranks for peptide substrates. **f,** Distal docking recognition on four held-out kinase–substrate pairs lacking experimental co-crystal structures (Appendix). True-kinase ranks (left) for full-length substrates compared with *±*7-residue peptides. Computational alanine scans (right) across *−*60 to +60 residues around the phosphosite, peak-normalised drops in AFK affinity (*−*Δlogit clipped at 0, peak drop at upper right) aligned with validated distal docking motifs or helices.

Two broad classes of protein features determine the specificity of kinase–substrate interactions ^15,16^. The first is the short sequence motif surrounding the phosphorylated residue, which is recognised by the kinase’s catalytic cleft. The second comprises features distant from the phosphorylation site, such as docking motifs that bind surfaces of the kinase or its regulatory subunits away from the active site ^15,17^. Current kinome-wide predictions are based almost entirely on the first class, most commonly modelled using position-specific scoring matrices (PSSMs). Derived from peptide libraries or known substrates, these matrices describe the preference of a kinase for each amino acid at each position around the phosphorylation site ^2,18^. PSSMs have made kinome-wide prediction possible, but they have three major limitations. First, they treat each position independently, and so cannot capture residues that act in combination; second, they consider only a short stretch of sequence, and so cannot capture distal determinants; and, finally, they must be measured for each kinase, which prevents their use for kinases that have not been characterised experimentally. Deep-learning models trained on short sequence windows or PSSM-derived scores inherit these limitations and remain confined to local sequence information ^19,20^. Given that kinase specificity is fundamentally determined by the three-dimensional fit between kinase and substrate, overcoming this predictive ceiling requires moving from linear sequence motifs to 3D structure to decode cellular signalling.

### Decoding signalling through structure

We present AlphaFold Kinome (AFK), adapted from AlphaFold 3 (AF3) ^3^, which predicts whether a kinase phosphorylates a substrate site from their full-length sequences and catalytic cofactors. Because a site may be targeted by several kinases (not all of which are known), we frame discovery as a ranking task on an organism’s entire kinome so that the kinases that phosphorylate the site (its cognate kinases) rank highest (closest to rank 1). In humans, AFK ranks all 372 catalytically active serine/threonine kinases for each site ^21^. We measure performance by the median rank of the known kinase across sites (median true-kinase rank, MTKR; 1 is best) and by the area under the cumulative rank distribution up to rank 25 (auCDF@25; 0 to 1, higher is better), which summarises how well all known kinase–site pairs are recovered near the top of the ranking. We evaluate AFK on a held-out split of human phosphorylation sites, where neither the test sites nor similar sites were used for training. Thus, our test split mimics the practical task of assigning newly observed phosphorylation sites across a fixed proteome. Because known kinase–substrate annotations are heavily skewed towards a few intensively studied kinases (such as CDK1 and AKT1), these well-studied kinases were confined to training, and test sites were balanced across the eight major serine/threonine kinase groups. This prevents predictors from scoring well merely by defaulting to frequently annotated kinases and ensures that metrics reflect performance across the breadth of the kinome.

On held-out sites, AFK outperforms both experimentally derived state-of-the-art PSSMs ^2^ and machine-learning models based on protein language models ^19,20^. AFK lowers the median rank of the known kinase from 33 for the experimentally derived PSSMs of Johnson et al. ^2^ nearly threefold to 12 (Fig. 1b; 12 versus 31 when restricted to the 310 kinases profiled by PSSMs), and outperforms all baselines on auCDF@25 and secondary metrics (Table 1). Unlike AFK, PSSMs are summary profiles derived directly from experimental peptide-array screens rather than trained on kinase–substrate pairs. By contrast, two sequence-based models applying protein language model embeddings to kinases and *±*7-residue substrate peptides, KolossuS ^20^ and DARKIN ^19^, perform worse than both AFK and PSSMs when retrained on the same split (MTKR of 44 and 46; Fig. 1b and Table 1). AFK also represents a superior method to ranking with AF3 itself, which performs poorly whether kinases are ranked by its interface confidence or by a classifier trained on its unmodified internal representations (Fig. 1b). This shows that static structure prediction alone does not resolve kinase specificity, and instead structural representations must be refined to maximise predictive accuracy (Fig. 1b and Table 1). Given the diversity of the kinase repertoire in humans, we also examined performance at more granular scales, and found AFK to remain superior to PSSMs across all eight kinase groups and across the majority of tested kinase families (Fig. 1c,d).

**Table 1.** Kinome-wide human kinase–substrate recovery on the held-out test set.

| **Model** | **auCDF@10**↑ | **auCDF@25**↑ | **Accuracy@10**↑ | **ATKR**↓ | **MTKR**↓ |
|---|---|---|---|---|---|
| **AFK** | **0.3150** | **0.4458** | **47.00%** | **56.40** | **12.0** |
| KolossuS<sup>20</sup> | 0.1292 | 0.2459 | 21.56% | 97.30 | 44.0 |
| DARKIN<sup>19</sup> | 0.1505 | 0.2524 | 23.01% | 93.61 | 46.0 |
| AF3-Pairformer | 0.0724 | 0.1382 | 13.13% | 132.80 | 100.0 |
| AF3-iPAE | 0.0387 | 0.0718 | 7.78% | 149.76 | 131.0 |
| PSSM<sup>2</sup> | 0.1648 | 0.2800 | 29.98% | 71.94 | 33.0 |

Kinome-wide recovery across *n* = 617 held-out human Ser/Thr phosphosites (935 validated kinase–site interactions) ranked against all *K* = 372 catalytically active human Ser/Thr kinases, where higher auCDF and Accuracy@10 and lower ATKR and MTKR indicate stronger recovery. Horizontal rules separate AFK, supervised baselines trained on identical splits, zero-shot structural ranking with unmodified AF3 (AF3-iPAE)<sup>3</sup> and experimental peptide-array profiling (Kinase Library v1.2.0 PSSMs)<sup>2</sup>. The supervised baselines comprise two protein language model predictors (KolossuS on frozen ESM2-15B embeddings<sup>20,55</sup>; DARKIN on frozen ESM1v embeddings<sup>19,56</sup>) and a single-layer Pairformer classifier on frozen AF3 features (AF3-Pairformer).

To further analyse AFK’s performance over PSSMs, we conducted two targeted *in silico* analyses probing local motif interactions and distal substrate context. First, to isolate local active-site recognition, we evaluated AFK on cropped 10-residue substrate peptides without substrate alignments, restricting it to the exact local catalytic window scored by PSSMs. On held-out substrates whose flanking motifs combine canonical favoured residues with multiple PSSM-disfavoured residues, AFK recovered the cognate kinase far more accurately than PSSMs did (Fig. 1e), indicating that AFK accommodates flanking residues within their 3D active-site context even where PSSMs strongly penalise individual positions. Second, comparing 15-residue peptides with full-length substrates showed that AFK draws on sequence context far beyond the catalytic window (Fig. 1f, left). To test whether this gain reflects specific distal docking determinants, we performed *in silico* single-residue alanine scanning across four held-out substrates containing characterised docking motifs or binding helices ^22–27^ (Appendix). Mutating these distal elements specifically reduced predicted affinity for the cognate kinase (Fig. 1f, right). Thus, AFK surpasses position-independent PSSMs by integrating complex 3D active-site context with distal determinants of kinase specificity.

Phosphorylation *in vivo* further requires the kinase and substrate to share cellular expression, localisation and cell-cycle stages ^28,29^. Thus, we incorporated this information into predictions through contextual reranking with agentic large language models on a separate temporal holdout of 250 post-2023 human sites using pre-2023 records to limit post-discovery curation contamination (Appendix). After auditing agentic thinking traces to ensure no leakage, we found that agentically reranked AFK improved recovery on sites with *in vivo* evidence as expected, but not on sites with *in vitro* evidence only, where cell biological information is not expected to aid prediction accuracy (Appendix Fig. 1a–c).

### The AlphaFold Kinome architecture

AFK takes the amino acid sequences of a kinase and a substrate and predicts whether the kinase phosphorylates a given target site, returning ranking scores and calibrated probabilities rather than a 3D complex structure (Fig. 2a). Because unmodified AF3 is trained to fold bound complexes rather than model transient interactions ^3^ (Fig. 1b), AFK adapts AF3’s internal structural representations for catalytic specificity. To do so without overwriting what AF3 has learnt about protein structure, AFK keeps the AF3 weights fixed and adds small trainable modules (low-rank adapters, LoRA) ^30^ to every layer of its trunk. Each complex automatically includes the catalytic cofactors Mg^2+^ and ADP, and a dedicated cropping scheme keeps the catalytic domain, the cofactors and the target site in view alongside distal regions of the substrate. An ensemble of 16 prediction heads then reads out the interface between kinase and substrate and combines it with the sequence immediately around the site, with active-site-anchored cropping and catalytic-motif-conditioned structural supervision (anchoring on the conserved kinase active-site DFG, HRD and VAIK catalytic-triad motifs) guiding trunk adaptation during training. Each head predicts both the strength of the interaction and its uncertainty, and each is trained on a different subset of the data to improve the estimation of uncertainty. The model is trained both to classify pairs and to rank true pairs above false ones, using losses that limit the influence of noisy or mislabelled examples. During training, true complexes are also supervised with AF3-predicted structures whereas false pairs are pushed apart; omitting these structural heads at inference allows fast, sequence-only prediction across whole proteomes.

**Fig. 2.**
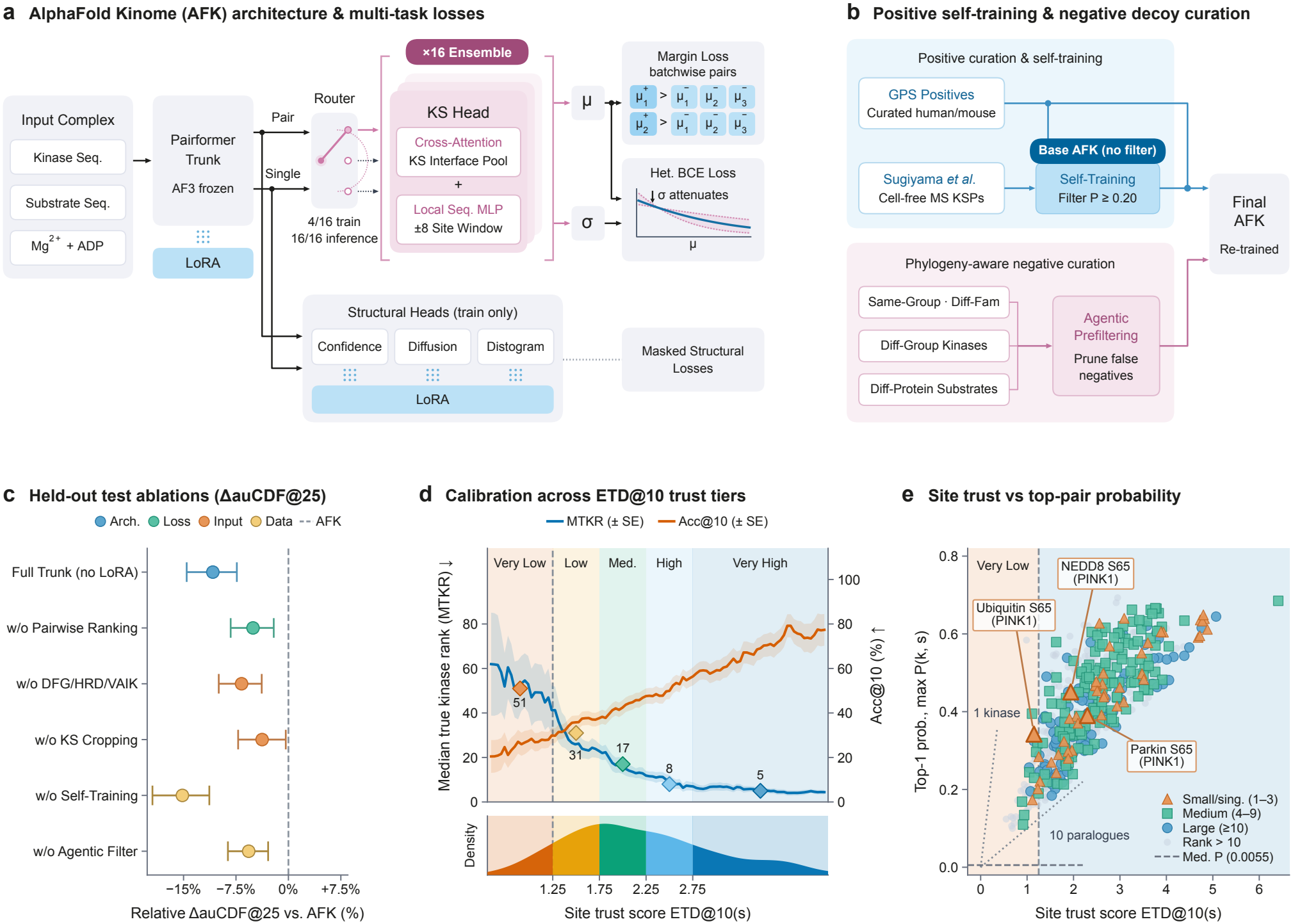
AlphaFold Kinome architecture, data curation, and calibrated substrate trust tiers. a, AFK architecture. Kinase and substrate sequences with fixed Mg^2+^ and ADP cofactors pass through a frozen AF3 trunk adapted with LoRA. A router activates 4 of 16 kinase–substrate heads during training and all 16 at inference; each head combines kinase–substrate interface attention with a local site-window network to predict affinity *µ* and uncertainty *σ* under pairwise ranking, uncertainty-weighted classification and training-only structural losses. **b,** Training curation. Curated mammalian positives from the Group-based Prediction System (GPS 6.0) 31 train Base AFK, which filters cell-extract mass-spectrometry screens 32 (*P* (*k, s*) *≥* 0.20) via self-training. Three-tier phylogenetic negatives undergo agentic prefiltering before final AFK training. **c,** Component ablations: individually removing self-training filtration, LoRA trunk adaptation, catalytic-motif conditioning (on active-site DFG, HRD and VAIK motifs), cropping, ranking loss or agentic negative filtering reduces kinase recovery on held-out human sites relative to full AFK. Points show three-seed pooled rank estimates across *n* = 617 held-out human sites and error bars show 95% site-clustered BCa bootstrap confidence intervals (*B* = 10, 000). **d,** Performance across site trust tiers on held-out human sites (*n* = 617). Top: Median true-kinase rank (diamonds mark tier medians) and top-10 accuracy with increasing ETD@10; bands show *±*1 bootstrap s.e. Bottom: test-site ETD@10 distribution. **e,** Highest single-kinase probability versus site trust (ETD@10) across held-out human sites (showing the *n* = 290 top-10 hits by kinase family size). 1 kinase and 10 paralogue lines outline behaviour if all probability mass was shared evenly on only the correct kinase(s) in a ranking with 1 or 10 hypothetical true kinases.

We first trained a base AFK model on roughly 15,000 literature-curated human and mouse Ser/Thr kinase–substrate pairs compiled in the Group-based Prediction System database (GPS 6.0) ^31^, excluding all held-out sites and homologous peptide regions. Negative examples paired each substrate with kinases from other families, or each kinase with sites on other proteins. Kinases from the same family as the known kinase were never used as negatives, because they may share its substrates. As curated literature is sparse for understudied kinases, this base model was used to filter roughly 198,000 candidate pairs from large-scale kinase screens in human cell extracts ^32^, adding about 4,400 high-confidence pairs to the training set (self-training). Because some negative examples will be true but unannotated pairs, we also used an AI agent to remove negatives that it judged biologically plausible on the basis of database and literature evidence (Fig. 2b and Appendix Fig. 1d). Controlled ablations show that both data curation and architectural adaptations substantially improve accuracy: omitting self-training filtration of the cell-extract screen and fine-tuning the full AF3 trunk without LoRA caused the largest drops in held-out auCDF@25 (roughly 15% and 11%, respectively; Fig. 2c).

### Calibrated probabilities and site trust

For discovery, it is also important to know when a prediction can be trusted. AFK combines its predicted interaction strength and uncertainty into a calibrated probability that each kinase phosphorylates a site (Appendix Fig. 2a). Summing these probabilities over the ten top-ranked kinases estimates the number of true kinases expected among them (expected true discoveries, ETD@10; hereafter ETD), which provides a trust score for each site (Appendix Fig. 2b). Across five trust tiers, the median rank of the known kinase improves from 51 in the lowest tier to 5 in the highest. Predictions in the lowest tier are largely unreliable, allowing selective abstention while retaining 89.8% of test sites (Fig. 2d). ETD is a conservative measure of confidence due to the summation over 10 kinases. Thus, sites genuinely targeted by singleton or narrow-specificity kinases accumulate little paralogue support, and can fall into low ETD tiers even when a single cognate kinase has high probability (Appendix Fig. 2c,d). For example, the singleton kinase PINK1 targets Ubiquitin at S65, which AFK places in the Very Low ETD tier even though AFK correctly ranks PINK1 first with high probability (*P* = 0.34 versus 0.0055 median background; Fig. 2e). In practice, retaining sites with ETD *≥* 1.25 alongside individual pairs with high calibrated probability (such as *P* (*k, s*) *≥* 0.25) captures both multi-member families and high-confidence singleton substrates (Fig. 2e). Therefore ETD and *P* (*k, s*) both encode information about the reliability of AFK outputs, and should be interpreted together to ascertain confidence in a prediction.

### Capturing quantitative biophysics

Although AFK was trained only on whether or not a kinase phosphorylates a site, we tested whether its continuous scores track quantitative biochemical and cellular measurements across three experimental regimes relative to experimental local-motif PSSMs (Appendix Fig. 3a). First, across 30 human proteins whose docking-motif peptide affinities for the MAP kinases ERK2, JNK1 and p38*α* have been measured ^33,34^, AFK correctly ranked which MAP kinase binds each protein most tightly. This held even for pairs with no co-crystal structure available to AF3 during training. PSSMs, which see only the residues around the site, showed no relationship (Appendix Fig. 3b,c). Second, AFK scores correlated with peptide-array measurements of active-site specificity for held-out kinase–site pairs (Appendix Fig. 3d). Third, in human cells, AFK predicted the stoichiometry of phosphorylation (the fraction of copies of a protein that are phosphorylated at a site) for held-out CK2 sites ^35^, where AFK captured all of the information provided by PSSMs and more (Appendix Fig. 3e). The peptide-array and stoichiometry correlations also held for substrates with low sequence similarity to the training data (Appendix). As expected, the docking signal disappeared when AFK could not see the docking motif, either because it lay outside the part of a long substrate that AFK models or because the measurement was made on short peptides (Appendix Fig. 3c,e). At the residue level, ETD also tracked evolutionary constraint and known regulatory function across non-training human phosphosite codons independently of disorder or burial, exceeding PSSM motif scores on evolutionary and missense constraint and remaining robust after controlling for PSSM percentiles, structural features, protein abundance and study bias (Appendix Fig. 4). We conclude that AFK outputs are biologically meaningful, with the interaction probability and ETD capturing quantitative determinants of kinase–substrate recognition and sequence functionality, respectively.

**Fig. 3.**
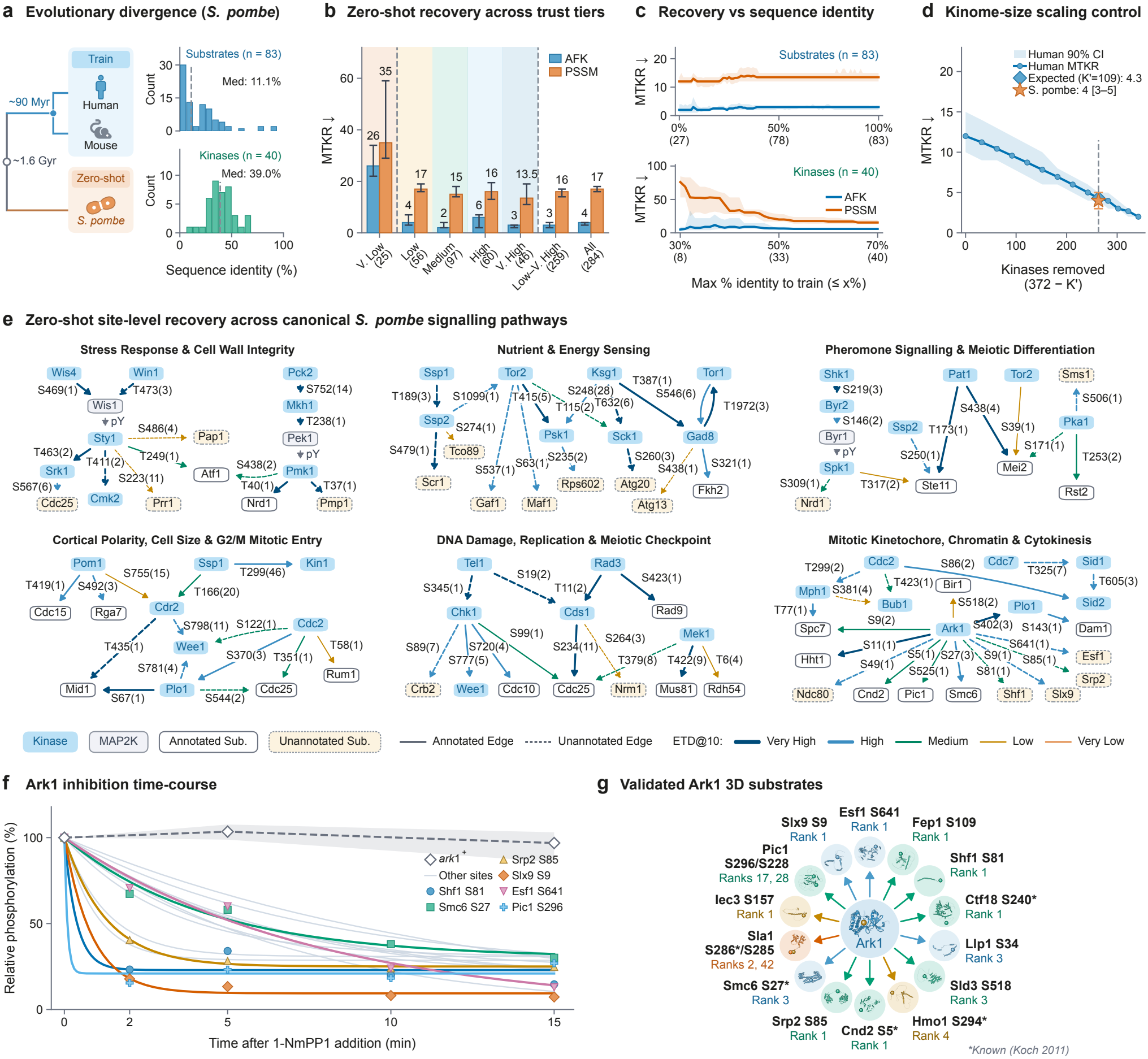
Zero-shot signalling pathway recovery across evolutionary divergence in fission yeast. a, Training clades versus *S. pombe* and maximum sequence identity to training proteins for unique substrates (*n* = 83, left) and kinases (*n* = 40, right). **b,** Zero-shot MTKR (*K* = 109) across experimentally validated unique Ser/Thr sites (*n* = 284) by quantile-matched ETD@10 tier for AFK versus Hungarian-aligned PSSMs 2 (error bars, *±*1 s.e. bootstrap intervals, Appendix). **c,** MTKR versus training sequence identity for substrates (*n* = 83) and unique kinases (*n* = 40). Site ranks are collapsed per protein; bands show *±*1 s.e. (2,000 protein bootstraps); parentheses denote cumulative counts. **d,** Expected MTKR on held-out human test sites (*n* = 617, *K* = 372; band gives 90% bootstrap confidence intervals) under kinase subsampling (*K^′^* = 109). **e,** Zero-shot site-level recovery across six curated canonical *S. pombe* pathways (MAP2Ks with pY arrows). Solid edges show the top-ranked annotated site (tier Low or above; tier, site and rank); dashed edges show the top-ranked reference site on known or candidate links lacking PomBase site annotations (excluded from enrichment testing). Across all non-self within-pathway PomBase links, AFK recovers 33/42 (79%) at rank *≤* 5 versus 7.19/42 (17.1%) by chance (one-sided Poisson–binomial *P* = 2.2 *×* 10*^−^*^25^; Appendix). **f,** *In vivo* mitotic phosphoproteomics after Ark1 inhibition: normalised intensities and exponential fits in *ark1.as3* for six representative and 10 other Ark1-specific sites, with *ark1*^+^ control median and IQR (*n* = 16). **g,** Fourteen Ark1-dependent mitotic substrates (16 sites, 11 unannotated; central Ark1 catalytic domain; AlphaFold cartoons), showing trust tier and rank. Asterisks denote five previously reported sites (PomBase or Koch et al. 39).

**Fig. 4.**
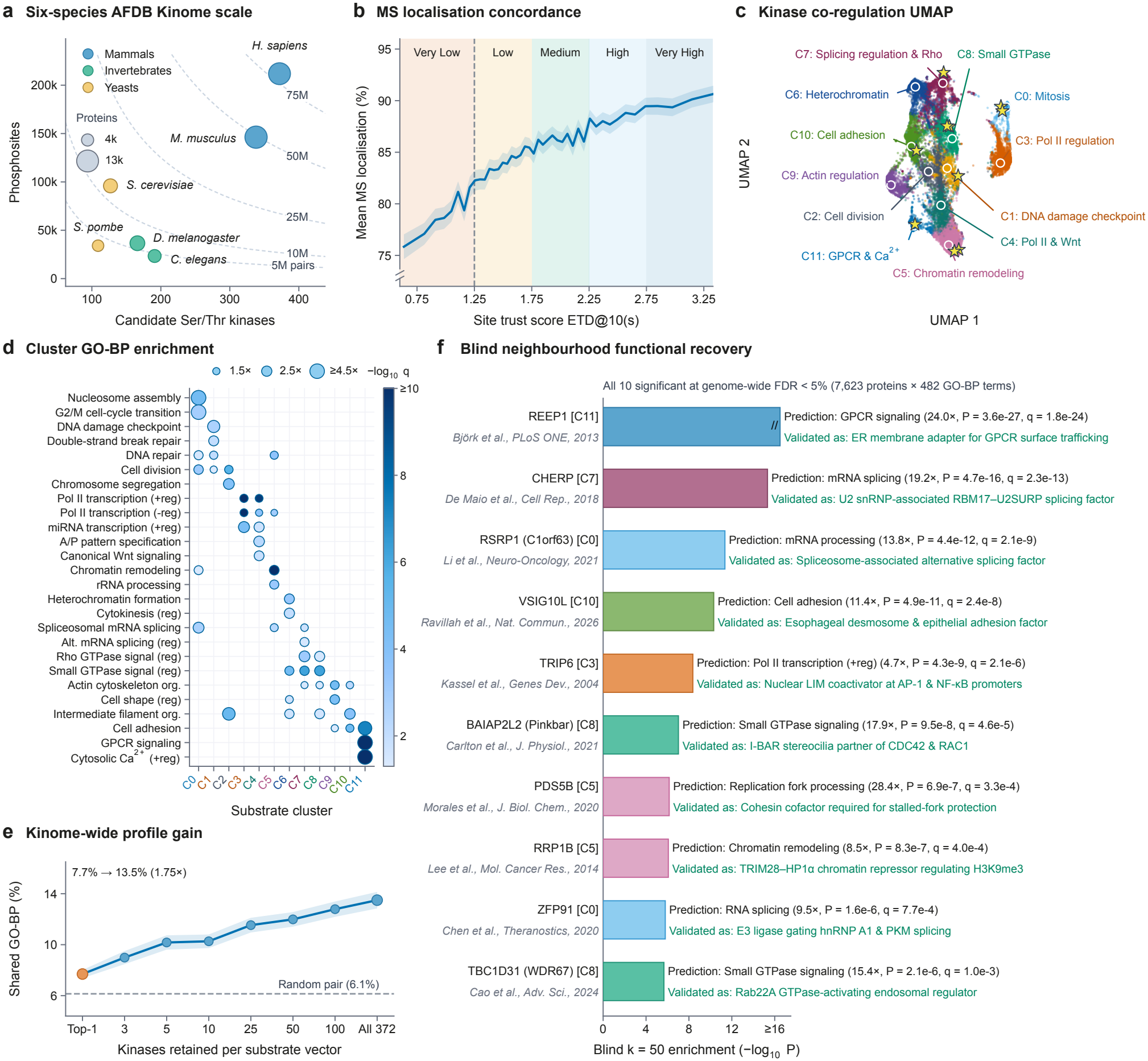
AFDB KSI coverage, trust calibration and functional co-regulation. a, Proteome-wide AFK predictions in AFDB spanning human and five model eukaryotes (548,045 Ser/Thr phosphosites, 1,303 kinases and 154.7 million kinase–site predictions; circle area scales with unique phosphoproteins). **b,** Experimental confidence in phosphosite localisation derived from Ochoa et al. 12 against ETD values for *n* = 105, 908 human Ser/Thr sites. Curve and band show binned mean and 95% confidence interval (two-sided Spearman *ρ* = 0.19, *P <* 10*^−^*^300^). **c,** Unsupervised UMAP projection and k-means clustering of *n* = 22, 491 very-high-confidence human phosphosites (ETD@10 *≥* 2.75 across 7,679 proteins) derived from predicted interaction profiles across all 372 Ser/Thr kinases (circles mark cluster density modes; stars mark driver phosphosites of proteins in **f**). **d,** Gene Ontology biological process enrichment per cluster across *n* = 7, 679 proteins (one-sided hypergeometric test, Benjamini–Hochberg *q <* 0.05; dot size shows fold enrichment). **e,** Full kinase profiles increase functional recovery across *n* = 1, 500 query sites, retaining progressively more predicted kinases per site increases the proportion of nearest-neighbour sites on other proteins that share a specific biological process (five nearest neighbours; mean *±* protein-clustered s.e.m.). **f,** Blind function prediction for ten experimentally characterised human proteins. Each protein’s function is predicted from enrichment among its 50 nearest-neighbour proteins in kinase-profile space (*n* = 7, 623 unique gene symbols across 482 GO-BP terms, 25–800 proteins per term; one-sided hypergeometric test); values beside bars show per-gene Benjamini–Hochberg *q*, and all ten pass genome-wide two-stage Benjamini–Bogomolov FDR *<* 5% across tested genes and separately remain significant after sequence-homology deduplication (*q <* 0.05; Appendix).

### Generalising across evolution

#### Zero-shot recovery in fission yeast

A major limitation of PSSMs is that they must be generated experimentally for each kinase, either by screening purified active kinase against peptide libraries or by characterising known substrates, which restricts their use in other organisms. Because AFK predicts specificity from structure, we hypothesised that it would transfer effectively to divergent organisms without requiring species-specific kinase profiling or orthologue matching. We tested this in the fission yeast *Schizosaccharomyces pombe*, which diverged from mammals more than a billion years ago and from which no kinase–substrate pairs were used in training ^36^. Across evaluated proteins, unique substrates share a median sequence identity of only *∼*11% with mammalian training proteins, and unique kinases *∼*39% (Fig. 3a).

For 284 fission yeast phosphorylation sites with experimentally established kinases ^37^, AFK ranked the known kinase at a median position of 4 out of 109 serine/threonine kinases, compared with 17 for human PSSMs matched to fission yeast kinases by sequence similarity (Fig. 3b). The median rank was 3 across the 91% of sites in the four trusted tiers approaching ground-truth accuracy (Fig. 3b). We next examined sites grouped by substrate and kinase sequence identity to any training protein in order to ascertain the generalisation capability of AFK to unseen sequences. AFK maintained robust generalisation across kinases and substrates with little sequence homology to the training set, outperforming PSSMs at every sequence similarity tier. However, we note that performance did vary more across kinase homology bins than across substrate homology bins, with weaker performance particularly at low kinase homology (Fig. 3c).

Median ranks were better in fission yeast than in humans because of the smaller kinome size in fission yeast (109 compared with 372). Accordingly, when we randomly reduced the number of candidate human kinases to 109, the expected median rank closely matched that observed in fission yeast (Fig. 3d). Performance therefore improves predictably as the set of candidate kinases is restricted. This restriction may arise from a smaller kinome or in practice may arise from prior knowledge of which kinases are plausible in a given cellular context.

#### Zero-shot signalling pathway recovery

We next asked whether these site-level predictions assemble into canonical signalling pathways. Across six canonical *S. pombe* signalling pathways, AFK recovered 33/42 (79%) annotated kinase–substrate links between pathway members within the top 5 of 109 kinases at a trusted site (versus 17% expected by chance; Appendix; Fig. 3e). Because roughly 98% of fission yeast phosphosites lack known kinases, unannotated links between pathway members nominate candidate sites for direct experimental testing (Appendix). For example, in the mitotic network, we observed a gap in annotated substrates for the Aurora kinase Ark1, the direct homologue of human AURKB. Although prior studies had annotated several mitotic Ark1 substrates in chromatin and kinetochore regulation ^38,39^, key effectors in established Ark1 processes, including inner centromere and outer kinetochore assembly ^40^, lacked site-level annotations, and broader mitotic nuclear programmes, such as nucleolar ribosome biogenesis and pre-mRNA splicing, had not previously been linked to Ark1. Across these processes, AFK predicted multiple new functionally relevant Ark1 targets near the top of the kinome ranking and with high confidence (Fig. 3e).

#### Validating mitotic Ark1 targets *in vivo*

To test these Ark1 predictions directly, and with them the ability of AFK to discover kinase–substrate relationships that were entirely unknown, we used fission yeast bearing an analogue-sensitive allele of Ark1 (*ark1.as3*). This allele is rapidly inhibited *in vivo* by a bulky ATP analogue that does not affect the wild-type kinase ^40,41^ (Appendix Fig. 5). We inhibited Ark1 in synchronised mitotic cells and followed phosphorylation across the proteome over 15 minutes by quantitative phosphoproteomics, using identically treated *ark1*^+^ control cells to exclude changes that do not depend on Ark1 (Fig. 3f and Appendix Fig. 6). Ark1 inhibition caused rapid and specific loss of phosphorylation at 16 sites on 14 proteins. Eleven of these sites had not previously been linked to Ark1 (Fig. 3f,g). We observed that across the 109 fission yeast serine/threonine kinases, AFK had correctly ranked Ark1 first for half of the 16 sites (8/16) and within the top 5 for 13, with a median rank of 1.5 (Fig. 3g).

These results reveal a broader role for Aurora kinase in mitosis than previously recognised. Consistent with roles at centromeres and chromatin, Ark1 inhibition caused rapid dephosphorylation of previously unannotated sites on the inner centromere protein Pic1 and the histone-ubiquitination subunit Shf1, while confirming the previously reported Ark1 site on the SMC5/6 subunit Smc6 (S27^39^; Fig. 3f,g). Unexpectedly, acute Ark1 inhibition also triggered rapid dephosphorylation of proteins involved in nucleolar ribosome biogenesis and pre-mRNA splicing, including Esf1, Slx9 and Srp2, all ranked first by AFK (Fig. 3f,g). Together with AFK’s structural predictions, these rapid cellular dephosphorylation kinetics nominate candidate direct mitotic substrates linking Ark1 to inner centromere regulation and nuclear RNA processing, beyond its canonical roles in chromatin condensation and kinetochore assembly. We conclude that AFK generalises across more than a billion years of evolution and can help to discover new biology across divergent organisms.

#### Charting signalling networks at scale

As AFK generalises across organisms, we applied it to proteome-wide phosphorylation sites and serine/threonine kinases of human and five further model organisms (mouse, fruit fly, nematode worm, budding yeast, and fission yeast). Together these comprise nearly 550,000 sites across 1,303 kinases, totalling 154.7 million kinase–site predictions. We release these predictions in the AlphaFold Protein Structure Database (AFDB) (Fig. 4a; Resource availability). Across more than 211,000 human phosphorylation sites, 78.8% fall within the four trusted tiers (ETD@10 *≥* 1.25). Because large phosphoproteomic catalogues mix genuine signalling switches with technical localisation errors and incidental phosphorylation ^1,12^, we tested whether ETD helps prioritise high-validity sites across the human proteome. We noted that across more than 105,000 human Ser/Thr sites, ETD rose with mass-spectrometry site-localisation probability ^12^ (Fig. 4b). This suggests that ETD can also be applied to mass-spectrometry-based discovery as an orthogonal measure to uncover cases where the underlying phosphorylation site may not be genuine.

Pre-computed predictions also support agentic analysis of external datasets. For example, in Clinical Proteomic Tumor Analysis Consortium (CPTAC) cohorts, an agent querying AFK and public databases linked somatic *PTEN* mutation to elevated phosphorylation of the coenzyme A (CoA) regulator PANK4 at T406 across ten pooled tumour cohorts, endometrial carcinoma and glioblastoma (collinear with subtype within endometrial carcinoma; Appendix Fig. 7a,b). Consistent with AKT activity, pT406 correlated with PRAS40 pT246 across all ten cohorts (FDR *<* 0.05 in nine; Appendix Fig. 7c), and although absent from training, AFK ranked five of the six human AKT/SGK isoforms at ranks 1–5 (Appendix Fig. 7d). Because AKT and SGK3 phosphorylate PANK4 T406 *in vitro* ^42^ and AKT-mediated phosphorylation at T406 relieves suppression of *de novo* CoA synthesis ^43^, this case provides a retrospective illustration where combining the AFDB proteome-wide atlas with agentic analysis can turn proteogenomic associations into testable signalling hypotheses.

#### Kinase profiles encode protein function

We next asked whether the full profile of predicted kinases for each site, rather than only the top-ranked kinase, carries information about biological function. We clustered roughly 22,500 very-high-confidence human phosphorylation sites across *∼*7,600 proteins solely on the basis of their predicted interactions across the full human kinome, without using protein or functional annotations (Fig. 4c; Appendix). The resulting clusters were enriched for distinct biological processes based on their kinase interaction profiles alone (Fig. 4d). Importantly, using the full kinase profile increased the recovery of shared biological processes between neighbouring proteins by 1.75-fold (from 7.7% with the top-ranked kinase alone to 13.5% with the full kinase profile; Fig. 4e). Therefore we find that the combination of kinases predicted to act on a site, and also of those predicted not to, carries functional information.

Given that a substrate’s integration into cellular signalling pathways can often be indicative of function, we hypothesised that these relationships could be used to infer the functions of poorly characterised proteins. In a retrospective test, we predicted the roles of ten human proteins with experimentally established functions across seven functional clusters. The predictions used the annotations of each protein’s nearest neighbours in kinase-profile space, after excluding splice isoforms and collapsing paralogues and sequence homologues (Fig. 4f; Appendix). In these examples, the top-ranked unannotated biological process matched experimentally established functions, including spliceosomal mRNA splicing for CHERP ^44^, epithelial cell adhesion for the unannotated desmosomal factor VSIG10L ^45^, replication-fork processing for PDS5B ^46^, and small-GTPase signalling for TBC1D31^47^. We conclude that kinase signalling profiles predicted by AFK encode protein function, providing a way to generate hypotheses about the many proteins whose roles are unknown.

## Discussion

Deciphering cellular signalling networks at scale has been bounded by the limitations of modelling interactions with linear peptide motifs. AFK overcomes these ceilings by exploiting three-dimensional structural representations and learning complex active-site constraints and distal docking motifs directly. Thus we show that serine/threonine kinase–substrate recognition can be decoded through structural complementarity. Beyond the affinity outputs, the confidence of AFK not only allows robust interpretation of model outputs, but also carries biological information: much as the confidence score of AlphaFold (pLDDT) marks disordered protein regions ^48^, ETD marks phosphorylation sites that are more likely to be genuine and functional, which may help to prioritise the many sites of unknown function.

AFK predicts the intrinsic biochemical compatibility of a kinase and its substrate, which is necessary but not sufficient for phosphorylation *in vivo*. Cellular-context annotations narrow this gap, but we note that annotations are incomplete and biased towards well-studied kinases, limiting usefulness for understudied proteins. More broadly, by predicting which kinases act on each phosphorylation site, AFK opens up a further layer of biological regulation to systematic analysis, which can be combined with other tools and datasets to generate hypotheses across biological scales. We anticipate that combining predictive models with interpretable agents, both for reranking and for deep analysis, will be useful for biological discovery.

By leveraging structure-based representations, AFK reduces the need for species-specific experimental profiling across evolutionarily conserved kinase families. Our *in vivo* validation using the analogue-sensitive fission yeast kinase Ark1 shows that AFK achieves near-ground-truth substrate recovery when the candidate kinase space is naturally compact. This circumvents the need for species-specific recombinant kinase profiling, unlocking the kinomes of model organisms that have historically had poorer wet-lab characterisation.

AFK has several limitations. Across full kinomes, where an individual human site is typically biochemically compatible with several paralogous kinases, AFK’s primary role is to generate hypotheses and narrow experimental search rather than replace experiment. Increased accuracy can be obtained by focusing on the highest-confidence ETD tiers or by restricting the set of plausible kinases using prior biological context. Similarly, while phosphosite-disjoint evaluation mirrors discovery across multi-site human proteomes, predictive accuracy is highest for kinases with training relatives, whereas highly sequence-divergent kinases remain harder and represent a priority for future training-set expansion. In addition, AFK models the core kinase–substrate complex at inference without explicit non-catalytic regulatory subunits, so recognition driven purely by trans-docking to obligate partners (such as cyclins) represents an extension for future multi-chain models. AFK is also currently limited to serine/threonine kinases, and tyrosine kinase predictions were not evaluated or released here; these kinases are likely to require more explicit modelling of the domain-mediated interactions that recruit their substrates ^49,50^. Finally, because current annotations are incomplete, some apparent false positives are likely to be true but uncharacterised substrates, and distinguishing these from model errors will require continued experimental testing.

By pre-computing and releasing millions of predictions across human and five key model organisms, we provide a foundational resource to interrogate signalling systematically at scale and directly address the knowledge gap in signalling networks across organisms. At the proteome scale, full kinase interaction profiles also partition substrates into functional co-regulation modules, showing that combinatorial phosphorylation signatures encode biological roles beyond single primary kinase assignments. We hope that the incorporation of our predictions into AFDB enables researchers to re-interrogate legacy datasets and formulate novel testable network hypotheses. In summary, by rendering prediction of kinase signalling computationally tractable using structure-based modelling, AlphaFold Kinome establishes a foundation for decoding the signal-processing logic of the cell.

## Appendix

This Appendix summarises evaluation protocols, calibration and biophysical controls, biological and proteogenomic analyses, *in vivo* experimental validation, formal notation and AFDB atlas construction. This preprint accompanies the initial release of the AlphaFold Kinome predictions in AFDB while the full manuscript undergoes peer review; complete methodological details, code, and model weights will be released upon final publication.

### Evaluation metrics

Kinase–substrate discovery is evaluated per phosphosite by ordering all catalytically competent Ser/Thr kinases in the target organism by descending score, assigning ties their conservative worst-case rank. The 1-indexed true-kinase rank is defined as the rank of the highest-scoring experimentally annotated cognate kinase, where 1 indicates top-ranked recovery. Primary performance metrics are the median true-kinase rank (MTKR) across evaluated phosphosites and the normalised area under the cumulative rank distribution up to cutoff *m ∈ {*10, 25*}* (auCDF@*m*, scaled to [0, 1]). Per-group and per-family breakdowns (Fig. 1c,d) evaluate auCDF@25 over all validated positive pairs within each group or family using full-kinome ranks.

### Benchmark data controls

All human benchmark evaluations score the full panel of 372 active Ser/Thr kinases on every held-out site, including heavily studied kinases confined to training targets. Held-out human phosphosites and closely homologous human peptide clusters were excluded from model training, self-training and negative-curation stages, with zero exposure to held-out labels. Independent protein-level low-homology holdouts (Appendix Fig. 3c–e) and zero-shot cross-species evaluation in *S. pombe* (Fig. 3c) further verify that predictive gains do not depend on substrate-protein memorisation. Curated human- and mouse-kinase interactions used for model training and benchmark partitioning were drawn from GPS 6.0^31^, which integrates publicly available annotations from primary community resources including PhosphoSitePlus ^51^, Phospho.ELM ^52^, BioGRID ^53^, UniProtKB ^54^ and PubMed literature.

### Baseline models

All human baselines were evaluated on the same held-out test split across the full human catalytic Ser/Thr kinome, assigning the minimum score to kinases absent from an experimental catalogue alongside covered-kinase sub-panel evaluations.

Experimental motif baselines used Kinase Library v1.2.0 position-specific scoring matrices ^2^ (310 matrices overlapping the human catalytic kinome after excluding FAM20C; all 311 matrices retained for proteome-wide percentile covariates). Unmodified decapeptides (*−*5 to +4 without phospho-priming) were scored by multiplying flanking enrichment ratios and the central Ser/Thr favourability factor, ranking kinases directly by raw product scores rather than per-kinase background percentiles ^12^, which compress cross-kinase selectivity differences and reduced recovery on group-balanced splits. For *S. pombe*, human PSSMs were mapped one-to-one onto all 109 catalytic Ser/Thr kinases by sequence-distance alignment and Hungarian assignment. One-to-one Hungarian assignment was chosen to provide fair kinome-wide coverage across all 109 kinases without relying on curated external orthology databases (which leave over a quarter of the *S. pombe* kinome unmapped, 29/109) or granting conserved hub kinases multiple candidate matrices via many-to-one paralogue aggregation.

Sequence-based protein language model baselines scoring kinases against *±*7-residue substrate windows (two-stage KolossuS ^20^ over frozen ESM2-15B embeddings ^55^; and bilinear zero-shot DARKIN ^19^, alongside a 3-nearest-neighbour transfer variant, over frozen ESM1v-650M ^56^ or ESM2-650M representations) were reproduced and retrained from scratch on the same curated training and validation splits across three random seeds, reporting the top validation-set checkpoint for each. Unmodified AF3 baselines ^3^ comprised zero-shot co-folding ranked by negated interface predicted aligned error (AF3-iPAE), supervised single-block Pairformer probing (AF3-Pairformer; three seeds) over the frozen AF3 trunk using standard AF3 multimer cropping at 768 tokens, and auxiliary linear and multilayer perceptron probes (five seeds) using the 768-token kinase–substrate cropping scheme.

### Active-site and distal context analyses

To evaluate local active-site recognition of PSSM-penalised motifs on the human test split (Fig. 1e), validated kinase–substrate pairs covered by unprimed Kinase Library matrices ^2^ were scanned across positions *−*5 to +4 for motifs combining at least one favoured determinant (log_2_ enrichment *≥* 0.50) with at least two disfavoured flanking residues (log_2_ enrichment *≤ −*0.50). Evaluating AFK on the exact 10-residue (*−*5 to +4) substrate peptide without a substrate alignment so both methods observed identical local sequence context, we selected pairs ranked *≤* 20 by AFK and *>* 60 by unnormalised PSSMs, deduplicating by kinase, substrate and kinase group to obtain five held-out substrates spanning five kinase groups. To quantify distal structural context (Fig. 1f), full-length substrate inputs were compared against *±*7-residue peptides with matched sliced alignments across the full human Ser/Thr kinome, and *in silico* single-residue alanine scanning was performed across positions *−*60 to +60 relative to the phosphoacceptor (excluding position 0) on four held-out substrates harbouring characterised distal docking motifs or binding helices without experimental complex structures ^22–27^, recording the wild-type-referenced drop in mean head affinity logit clamped at zero.

### Inference, calibration and site trust

At inference, complexes use a deterministic 768-token sequence-centric crop preserving ADP, Mg^2+^ and the *±*7-residue phosphosite window with zero coordinate diffusion steps, evaluating all sixteen kinase–substrate heads. Held-out benchmark evaluations rank candidate kinases by pooling per-head affinity logits via temperature-scaled LogSumExp (*T* = 1.5), whereas calibrated kinome-wide scoring and shortlist trust rank candidates by calibrated pairwise interaction probability *P* (*k, s*), combining the mean affinity logit and mean aleatoric standard deviation across heads in a one-standard-deviation lower-confidence-bound logistic model fitted by *L*_2_-regularised logistic regression on the human validation split with exact Bayes prior-odds adjustment to a working nominal upper-bound prior of 7.0 Ser/Thr kinases per site (motivated by protein-level activity microarray estimates) ^57^ and applied across organisms without refitting (Appendix Fig. 2a).

Phosphosite reliability is summarised by expected true discoveries ^58,59^ summed across the ten top-ranked kinases (ETD@10), with shortlist horizon *m* = 10 selected by validation correlation scan to balance paralogue-family support against tail variance (Appendix Fig. 2b). Human whole-proteome quantiles (20%, 50%, 75%, 90%; ETD@10 cutoffs 1.25, 1.75, 2.25, 2.75) define five trust tiers from Very Low (ETD@10 *<* 1.25) to Very High; for the five non-human species, tier cutoffs were set by transferring the human proteome quantile shares to each organism’s kinome-wide ETD@10 predictions (tier thresholds for all six organisms in Table 2). Enrichment of singleton and small kinase families in the Very Low tier was evaluated by two-sided Fisher’s exact test alongside paralogue probability-mass decomposition on top-10 test hits (Appendix Fig. 2c,d).

**Appendix Fig. 1.**
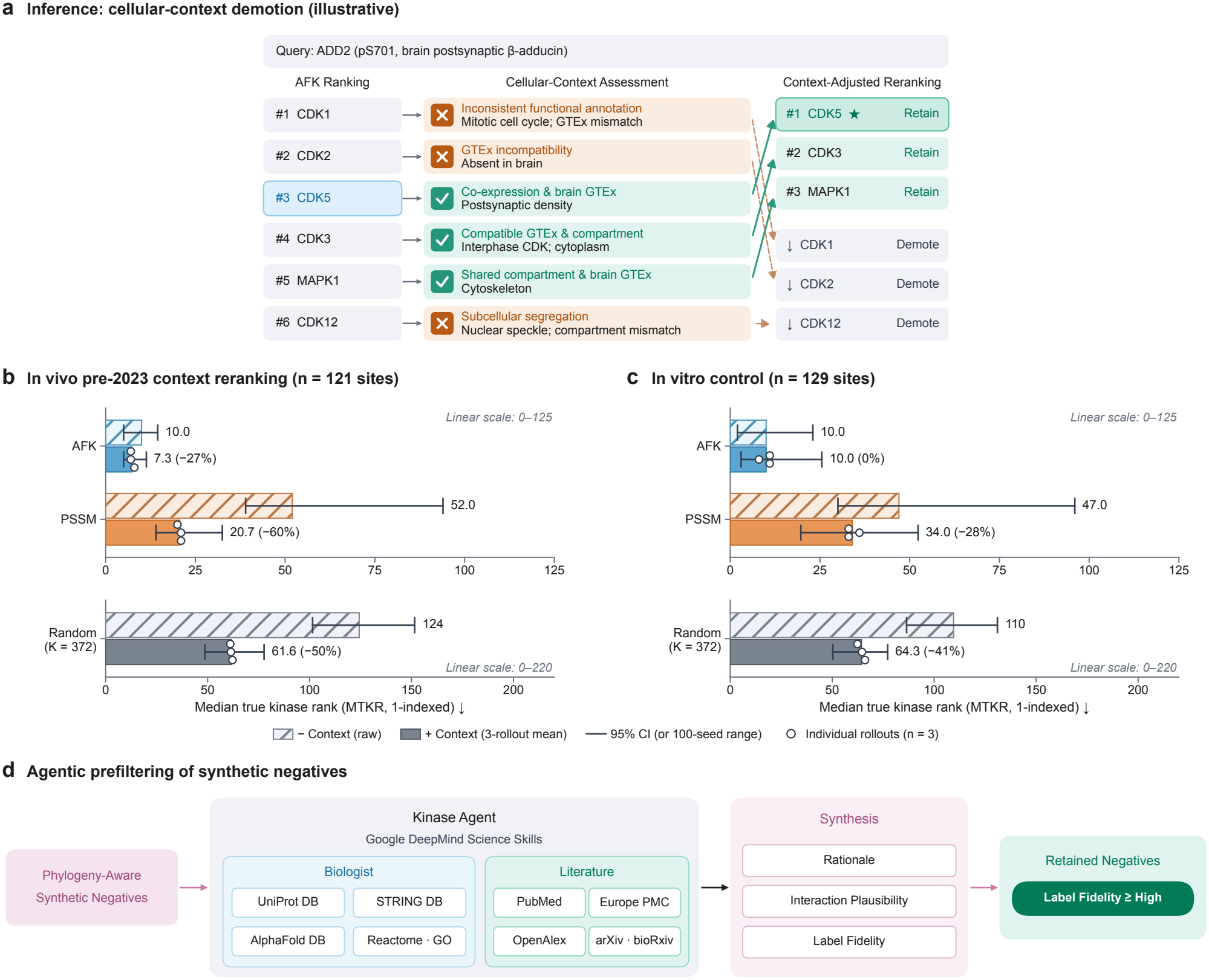
Cellular-context reranking at inference and agentic curation of training negatives. a, Phosphorylation *in vivo* requires biochemical compatibility alongside shared cellular context. For the brain postsynaptic substrate *β*-adducin (ADD2 pS701; top 6 of *K* = 372 kinases), soft contextual demotion lowers candidates incompatible with post-mitotic synapses (mitotic CDK1, non-brain CDK2 and nuclear-speckle CDK12) below compatible kinases, elevating cognate CDK5 from AFK rank 3 to rank 1. **b, c,** Soft contextual reranking (Gemini 4 Hydrogen using biological context frozen before 2023) improves kinase recovery on a temporal holdout of post-2023 PubMed-curated human sites with *in vivo* evidence (**b**; *n* = 121 sites, 235 pairs), where co-expression and compartment constrain physiological phosphorylation, while leaving AFK unchanged on sites supported only by *in vitro* assays (**c**; *n* = 129 sites, 310 pairs), where cellular boundaries do not apply (median true-kinase rank, MTKR; lower is better; mean of *n* = 3 rollouts across AFK, Kinase Library PSSMs 2 and random rankings). Error bars denote 95% substrate-clustered bootstrap confidence intervals (*B* = 2, 000; 100-seed 95% range for random). For AFK + context versus AFK alone on ΔauCDF@25: *in vivo* (*n* = 121), two-sided bootstrap *P* = 0.0005 (two-sided paired Wilcoxon *P* = 1.7 *×* 10*^−^*^5^); *in vitro* (*n* = 129), two-sided bootstrap *P* = 0.92 (two-sided paired Wilcoxon *P* = 0.45). **d,** Distinct training-time curation of negative examples: because incomplete databases leave true interactions unannotated, a Gemini multi-agent system evaluates biological plausibility across databases and literature to remove likely unannotated substrates, pruning 1,689 of 210,592 candidate decoys to retain 208,903 Ser/Thr training negatives.

**Table 2.** AFDB proteome-wide predictions six-species release summary.

| **Organism** | **TaxID** | **Phosphosites** | **Kinases** | **Predictions** | **ETD@10 Cutoffs** | **Phosphosite & Kinome Provenance** |
|---|---|---|---|---|---|---|
| *Homo sapiens* | 9606 | 211,888 | 372 | 78,822,336 | 1.25 / 1.75 / 2.25 / 2.75 | Ochoa et al.<sup>12</sup>, GPS 6.0, Sugiyama et al.<sup>32</sup>, Koenig et al.<sup>74</sup>; Kincore + UniProtKB (2025_03) |
| *Mus musculus* | 10090 | 146,251 | 338 | 49,432,838 | 0.95 / 1.45 / 1.95 / 2.50 | EPSD 2.0<sup>13</sup>, UniProtKB, GPS 6.0; KinBase + UniProtKB |
| *Drosophila melanogaster* | 7227 | 36,587 | 166 | 6,073,442 | 0.55 / 0.90 / 1.25 / 1.65 | EPSD 2.0<sup>13</sup>; KinBase + UniProtKB |
| *Caenorhabditis elegans* | 6239 | 23,369 | 191 | 4,463,479 | 0.55 / 0.90 / 1.30 / 1.70 | EPSD 2.0<sup>13</sup>; KinBase + UniProtKB |
| *Saccharomyces cerevisiae* | 559292 | 95,917 | 127 | 12,181,459 | 0.40 / 0.65 / 1.05 / 1.50 | EPSD 2.0<sup>13</sup>; KinBase + UniProtKB |
| *Schizosaccharomyces pombe* | 284812 | 34,033 | 109 | 3,709,597 | 0.35 / 0.60 / 0.95 / 1.35 | PRIDE PXD060298, PXD065701, PXD087301 and PomBase (6 Aug 2025); PomBase + Bimbó et al.<sup>75</sup> |
| **Total** | **—** | **548,045** | **1,303** | **154,683,151** | **5 tiers** | UniProt 2025_03 |

### Biophysical affinity and stoichiometry

Unweighted mean head affinity logits were evaluated across canonical human Ser/Thr phosphosites using the deterministic inference crop (Appendix Fig. 3). Strict homology holdouts excluded all training and negative-decoy substrates, gene-symbol orthologues and proteins sharing *≥* 30% MMseqs2 sequence identity at *≥* 50% alignment coverage against the ten primary training shards (exact UniProt and gene-symbol orthologue exclusions spanned all 20 shards; *E ≤* 10*^−^*^3^ ^60^).

Three experimental regimes were analysed. First, for equilibrium docking, competitive fluorescence polarisation *K_d_* measurements across 30 human proteins against ERK2, JNK1 and p38*α* ^33,34^ (right-censored at 150 *µ*M above 100 *µ*M) were compared against within-protein mean-centred symmetric top-3 AFK logits across 1,070 sites, partitioning MAPK sites into nominal and activation-loop PTM-adjusted inside-crop versus outside-crop controls. Second, for active-site specificity, AFK logits were compared with mapped Kinase Library decapeptide PSSMs 2 across *n* = 920 held-out test pairs spanning 168 kinases, stratified across unseen-kinase and atypical PIKK subsets. Third, for cellular phosphorylation stoichiometry, motif-targeting quantitative proteomics measurements after Lys-C and trypsin proteolysis, recombinant kinase phosphorylation and IMAC enrichment in gefitinib-sensitive PC9 and resistant PC9/gef cells ^35^ were evaluated across held-out CK2 (*n* = 351 and 419) and tryptic ERK2 (*n* = 608 and 626) sites. Inference used two-sided one-way and two-way (kinase *×* substrate) cluster-robust Wald *t*-tests, 4,000-draw weighted-midrank cluster bootstraps and 500,000 stratified within-protein Monte Carlo permutations, plus exact 6^8^ enumeration on the eight-protein MAPK holdout subset.

**Appendix Fig. 2.**
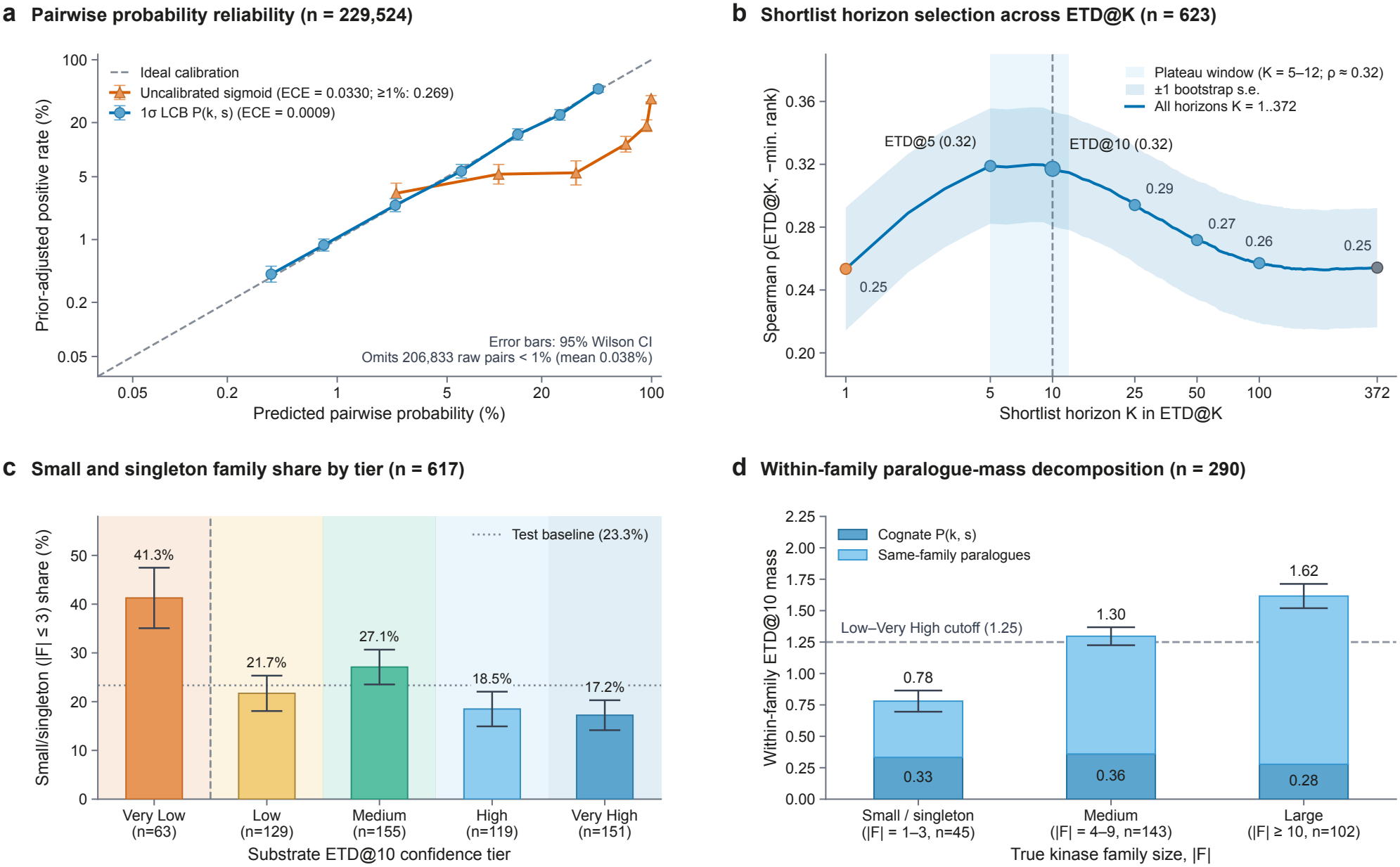
Probability calibration, shortlist trust and kinase family-size effects on ETD@10. a, Raw model scores strongly overstate the likelihood that a kinase phosphorylates a site (up to sixfold overconfident across *n* = 229, 524 held-out human pairs, 617 sites *×* 372 kinases). Accounting for predictive uncertainty yields calibrated probabilities that closely match prior-adjusted empirical discovery rates across the probability spectrum, making scores directly interpretable as expected hit rates. **b,** Summing calibrated probabilities over a site’s top *K* candidate kinases estimates the expected number of true discoveries in that shortlist (ETD@*K*). Across human validation sites (*n* = 623), agreement between ETD@*K* and true-kinase ranking peaks across a broad plateau of 5–12 kinases (two-sided Spearman *ρ* = 0.32 at *K* = 10), supporting a practical top-10 shortlist for site-level trust (ETD@10). **c,** Across held-out test sites (*n* = 617), substrates of singleton kinases or small families (three or fewer kinases) are enriched in the Very Low trust tier compared with retained tiers (41.3% versus 21.3%; two-sided Fisher’s exact *P* = 8.2 *×* 10*^−^*^4^). **d,** Among top-10 test hits (*n* = 290), the cognate kinase’s individual calibrated probability remains similar across small, medium and large families; larger families accumulate greater total ETD@10 simply because closely related paralogues share substrate specificity and add probability mass within the top 10. Error bars and bands show 95% Wilson confidence intervals (**a**), *±*1 bootstrap s.e. (*B* = 1, 000; **b**), binomial s.e. (**c**) and *±*1 s.e. (**d**).

### Biological correlates of ETD@10

Human Ser/Thr phosphosites were mapped to unique GRCh38 phosphoacceptor codons (GENCODE v46) ^61^, excluding AFK training positives, negatives and kinase proteins to retain *n* = 188, 294 codons across 12,000 proteins grouped into 20 ETD@10 bins aligned with the trust-tier thresholds (Appendix Fig. 4). For each codon, we averaged Phred-scaled AlphaGenome Atlas variant impact scores (AVI) ^62,63^ across missense and control synonymous single-nucleotide variants, AlphaMissense scores ^64^ across Ser/Thr-removing versus Ser*↔*Thr substitutions, and PhyloP 100-way conservation scores ^65^ across the three codon bases (*n* = 188, 286 codons; noting that AVI incorporates AlphaMissense and conservation features and AFK receives sequence alignments). Residue evolutionary age (*n* = 82, 520 codons) and quantitative perturbation regulation (top 1% response in *≥* 5 of 435 perturbation conditions; *n* = 65, 143 codons) were taken from Ochoa et al. ^12^. Relative solvent accessibility (RSA) was computed from AFDB v6 models 4 by the Shrake–Rupley method ^66,67^, calling sites buried at RSA *<* 0.2 and disordered when 25-residue windowed RSA (truncated near chain termini) exceeded 0.581^68^.

**Appendix Fig. 3.**
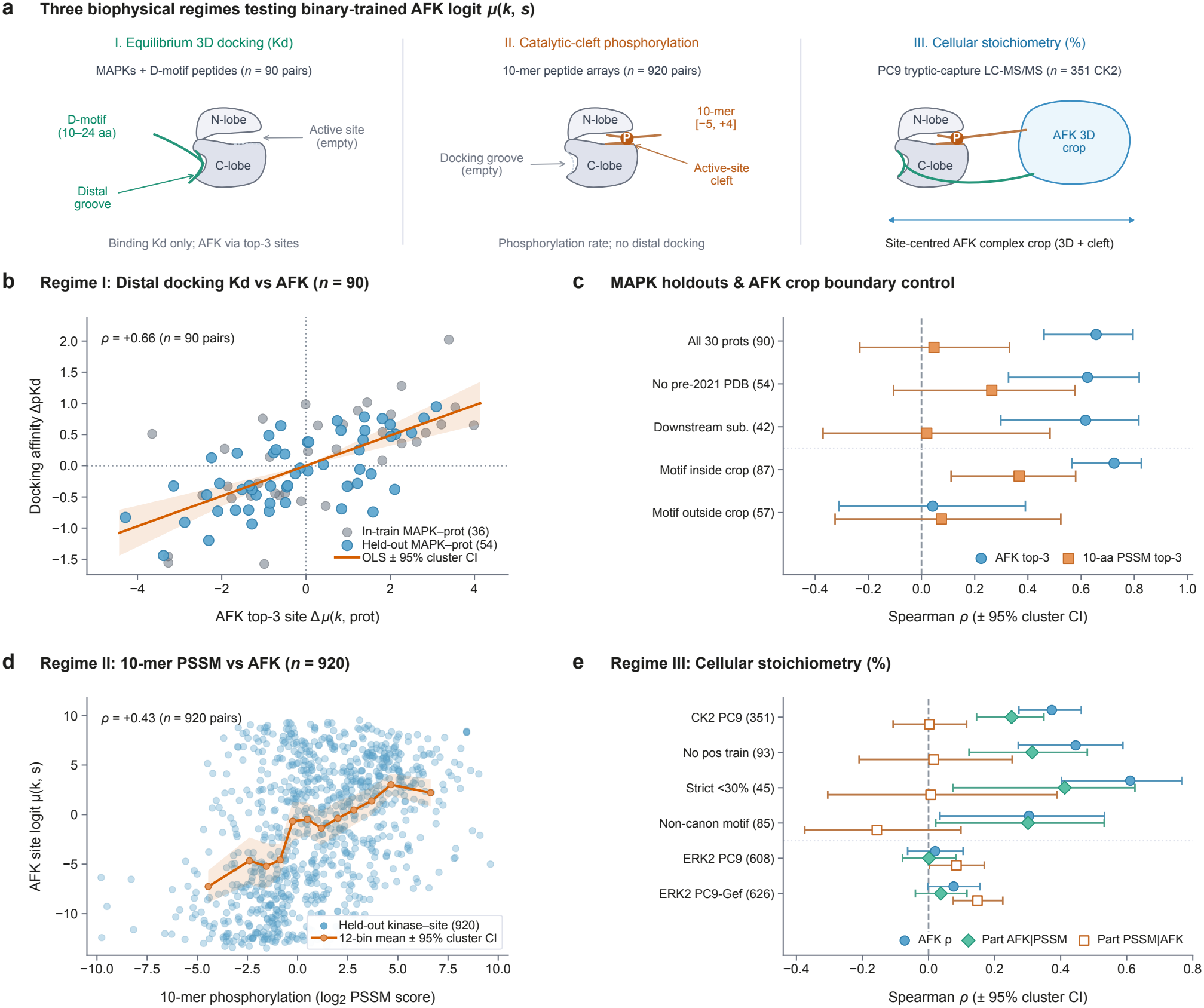
Continuous AFK scores capture distal docking affinity, catalytic-cleft selectivity and cellular stoichiometry. a, Three experimental benchmarks spanning distal MAP kinase docking 33,34, active-site 10-residue peptide specificity 2 and cellular phosphorylation stoichiometry 35. **b,** AFK recovers which MAP kinase (ERK2, JNK1 or p38*α*) binds a substrate’s distal docking motif most tightly across 30 human proteins (*n* = 90 pairs; Spearman *ρ* = 0.66, permutation *P ≤* 2.0 *×* 10*^−^*^6^), whereas local 10-residue PSSMs miss distal docking (*ρ* = 0.05). **c,** Holdout and sequence-window controls show AFK reads genuine docking interactions rather than memorised templates: agreement persists without pre-2021 crystal structures (*n* = 54, *ρ* = 0.62, *P* = 1.1 *×* 10*^−^*^4^), on downstream substrates and when the docking motif lies inside the substrate region seen by AFK, but vanishes outside that window (*n* = 57, *P* = 0.80). **d,** Within the catalytic cleft, AFK tracks 10-residue peptide-array specificity across held-out pairs (*n* = 920; *ρ* = 0.43, *P* = 1.3 *×* 10*^−^*^6^), including kinases without positive training examples or close homologues. **e,** In human PC9 cells, AFK predicts endogenous phosphorylation stoichiometry (the fraction of protein copies modified at a site) for CK2 substrates (*n* = 351; *ρ* = 0.37, *P* = 1.2 *×* 10*^−^*^12^) beyond local PSSMs, whereas tryptic digestion prior to *in vitro* recombinant ERK2 saturation decouples distal docking motifs from the measured stoichiometry and abolishes signal (PC9, *n* = 608; PC9/gef, *n* = 626). Shaded bands in **b, d** show analytical cluster-robust 95% confidence bands and error bars in **c, e** show 95% cluster-bootstrap confidence intervals; all tests are two-sided.

Two-sided Spearman correlations and the tier-5/tier-1 perturbation-enrichment ratio used 95% confidence intervals from 1,000 protein-clustered bootstrap resamples, whereas bin-mean curves and tier-proportion error bars used analytical protein-cluster-robust 95% confidence intervals. Robustness was tested by rank partial correlation jointly adjusting for AlphaFold structural features, top-ranked kinase, study-bias proxies (publications, training sites on the protein, distance to nearest training site and protein length), protein abundance (PaxDb 5.0) ^69^ and Kinase Library maximum and top-10 percentiles across all 311 matrices ^2^; by adjusting for mass-spectrometry evidence among Ochoa et al. ^12^ sites; by within-protein mean centring across proteins with *≥* 5 sites; and after excluding all validation, test and evaluation sites (*n* = 187, 226 codons).

**Appendix Fig. 4.**
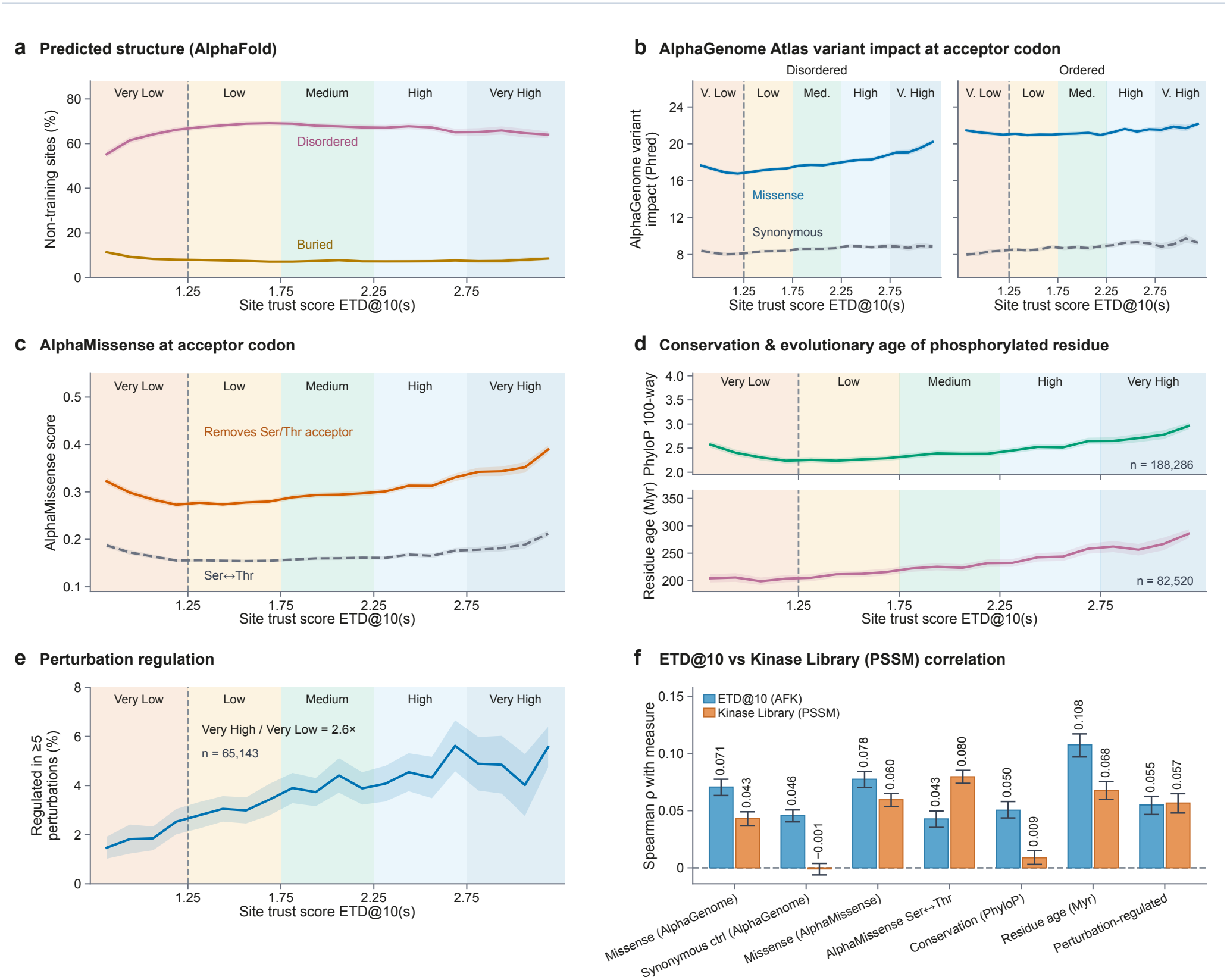
Higher ETD@10 trust marks structurally accessible, evolutionarily constrained and dynamically regulated phosphosites. Across human Ser/Thr phosphosites excluded from AFK training and kinase proteins (*n* = 188, 294 sites across 12,000 proteins), higher ETD@10 trust tiers consistently track independent hallmarks of functional phosphorylation. a, Sites in higher trust tiers occur more often in AlphaFold-predicted disordered regions and less often in buried protein cores (Appendix), consistent with the structural accessibility required for kinase recognition. b, Predicted genetic variant impact at the phosphoacceptor codon (AlphaGenome Atlas) increases with ETD@10 for missense substitutions relative to synonymous controls, most clearly within disordered regions where baseline sequence constraint is otherwise low. c, Predicted variant pathogenicity (AlphaMissense) rises much more steeply with ETD@10 for substitutions that remove the Ser/Thr acceptor than for conservative Ser*↔*Thr changes that preserve phosphorylation potential, indicating selection to maintain phosphorylation. d, Higher-trust sites show stronger vertebrate sequence conservation (PhyloP 100-way; *n* = 188, 286) and older evolutionary origins 12 (*n* = 82, 520). e, Quantified sites that respond dynamically across *≥* 5 experimental perturbations in the Ochoa et al. 12 atlas (*n* = 65, 143) are enriched 2.6-fold (95% bootstrap confidence interval, 2.2–3.0) in the Very High relative to the Very Low trust tier. f, Two-sided Spearman correlations (*ρ*) comparing ETD@10 against each site’s best Kinase Library (PSSM) motif percentile show stronger ETD@10 alignment with missense impact, conservation and evolutionary age. Shaded bands in a–d and tier error bars in e show analytical protein-cluster-robust 95% confidence intervals, whereas the enrichment ratio in e and Spearman error bars in f show 95% protein-clustered bootstrap intervals.

### Cellular-context reranking at inference

In the same spirit as our agentic negative curation (Appendix Fig. 1d), cellular-context reranking applies biological context *post hoc* while leaving AFK weights and training data unchanged. Because the main held-out human split predates 2023 (meaning its discoveries can already be reflected in pathway and interaction graphs even after masking identifiers and stripping enzymatic edges), we froze context databases before 2023 and evaluated on a separate temporal cohort of *n* = 250 human Ser/Thr phosphosites (545 kinase–site pairs, 150 substrates) curated from PubMed publications from May 2023 onwards. Context was drawn only from pre-2023 releases: Reactome v82^70^, STRING v11.5 physical and co-expression channels ^71^, BioGRID 4.4.215^53^ with enzymatic-assay pairs removed, GTEx v8^72^ expression across 51 primary somatic tissues and DeepLoc 2.0 localisation ^73^. All 250 sites were ranked across the human Ser/Thr kinome; none were AFK training sites, and assay annotations separated *in vivo* cellular sites (*n* = 121 sites, 235 pairs) from *in vitro* controls (*n* = 129 sites, 310 pairs).

For each substrate, Gemini 4 Hydrogen classified all candidate kinases in single-turn requests (temperature 0) from de-identified records containing only these fields, without identifiers, sequences, literature or AFK scores, assigning each kinase to one of six verbal tiers from specific pathway or interaction anchor to hard physical barrier across three independent rollouts with re-shuffled candidate blocks. All inference trajectories and structured outputs were audited *post hoc* to verify strict adherence to the de-identified inputs, schema compliance and the absence of data leakage or reliance on withheld identifiers, sequences, scores or literature. Tiers were converted into unfitted additive logit offsets, so that context shifts but never removes candidates. Offsets were added to AFK logits (s.d. 1.02), scaled by 2.67 for Kinase Library v1.2.0 PSSM log_2_ scores ^2^ to match variance, and added to random scores drawn from a normal distribution with s.d. 1.02 (100 seeds). MTKR and auCDF@25 were averaged across rollouts with 95% confidence intervals from 2,000 substrate-clustered bootstrap resamples.

### Agentic somatic proteogenomic analysis

For the somatic proteogenomic case study (Appendix Fig. 7), an author-directed Gemini coding agent built on Google Antigravity with Google DeepMind Science Skills ^76^ (Resource availability) screened driver–phosphosite associations across LinkedOmicsKB ^77^ and ten CPTAC Pan-Cancer v1.2 cohorts ^78–80^. Associations were shortlisted when a curated downstream-kinase rule matched the direction of change, a rule kinase ranked in the AFK top 5 at a non-training site with ETD@10 *≥* 1.85 (a pre-recalibration screening threshold; PANK4 T406 itself scores ETD@10 = 3.51, Very High, under the final cutoffs), the rule kinase and its paralogues ranked below 30th by a preliminary Kinase Library score, and two-sided protein-adjusted *P ≤* 0.005 (or LinkedOmicsKB meta-*P ≤* 10*^−^*^4^). From this shortlist, PANK4 T406 was selected as a retrospective positive control after literature review identified published biochemical evidence of AKT phosphorylation at T406, and its absence from all AFK training partitions was confirmed subsequently.

Within each cohort, phosphosite abundance was regressed on somatic mutation status adjusting for substrate protein abundance by two-sided ordinary least squares with Benjamini–Hochberg FDR correction across sites; pooled models across *n* = 662 tumours added log_10_(TMB + 1), *PIK3CA* and *PIK3R1* mutation status and cohort fixed effects, with sensitivity analyses testing HC3 standard errors, 20,000 label permutations, microsatellite-stable *POLE*-wild-type endometrioid restriction, deep-deletion inclusion and endometrial genomic subtype adjustment 81. Concordance with AKT pathway activity was evaluated by two-sided Spearman correlation of protein-residualised pT406 with 15 quantified AKT substrate sites and three control sites (RPS6 S235/S236, NDRG1 T346), combined across cohorts by Stouffer’s method under standard and Fieller Spearman variance. Kinases were ranked by AFK calibrated probability and official Kinase Library percentile 2 alongside UniProt ^54^ and OmniPath ^82^ annotations (Resource availability).

### Cross-species evaluation in *S. pombe*

Zero-shot cross-species evaluation was performed on *n* = 284 low-throughput *S. pombe* Ser/Thr phosphosites (83 substrates, 40 kinases) curated from PomBase ^37^ with ‘Inferred from Direct Assay’ or ‘experimental evidence’ qualifiers and ranked across all *K* = 109 catalytically active *S. pombe* Ser/Thr kinases curated from PomBase and Bimbó et al. ^75^. Maximum sequence identity to mammalian training proteins was computed via MMseqs2 easy-search (sensitivity 7.5), normalising identical aligned residues by the shorter protein length (0% when unaligned). To evaluate homology generalisation without densely annotated multi-site hubs dominating averages (Fig. 3c), site-level 1-indexed ranks were collapsed to a single median rank per unique substrate (*n* = 83) or unique kinase (*n* = 40), and cumulative protein-macro MTKR was computed across all proteins at or below each sequence-identity threshold (*≤ x*%), with *±*1-s.e. uncertainty bands estimated across 2,000 protein-level bootstrap resamples. Kinome-size scaling on held-out human test sites modelled outscoring non-cognate kinases by binomial thinning across 1,000 Monte Carlo draws and 2,500 bootstrap-plus-binomial replicates for 90% confidence intervals (Fig. 3d).

Signalling pathway recovery was evaluated across a reference *S. pombe* phosphoproteome of 34,033 Ser/Thr sites on 3,580 proteins combining mass-spectrometry sites (localisation probability *≥* 0.75), PomBase annotations and curated literature sites (provenance and PRIDE accessions in Table 2). Within six canonical *S. pombe* signalling pathways curated from PomBase and the literature (Fig. 3e), nodes were grouped into Ser/Thr kinases, dual-specificity MAP2Ks (tyrosine activation-loop phosphorylation shown outside Ser/Thr scope) and substrates. Each directed Ser/Thr protein pair was assigned the site in ETD@10 tier Low or above that minimised AFK’s rank for that kinase (ties broken by highest ETD@10), restricted strictly to experimentally annotated sites on known links (PomBase supplemented with Koch et al. ^39^ for mitotic Ark1) and searching all reference sites on unannotated links lacking PomBase site annotations (dashed edges; shown for site nomination and excluded from enrichment testing because taking the minimum rank across all detected sites on multi-site substrates elevates background top-rank rates; experimentally assayed mitotic Ark1 targets display the validated site). Across all 42 non-self PomBase Ser/Thr pairs connecting proteins within the same pathway, pathway recovery (annotated kinase ranked *≤* 5 of 109 at *≥* 1 tier Low or above annotated site) was tested by exact one-sided Poisson–binomial test against both a kinase-matched empirical proteome null (accounting for multi-site substrates) and a uniform 5/109 rank null.

### Ark1 validation and phosphoproteomics

To validate *de novo* mitotic substrate predictions for the Aurora kinase Ark1, we used an analogue-sensitive gatekeeper allele (*ark1.as3*) susceptible to rapid selective inhibition by bulky ATP analogues *in vivo* ^40^, in combination with a temperature-sensitive *cdc25-22* allele for synchronisation ^83^. The *ark1.as3* allele was ordered as a gBlock (IDT), cloned into a pFA6a vector ^84^ via HiFi DNA assembly (NEB), and linearised via PCR. The *ark1.as3* strain was generated by lithium acetate transformation of this fragment ^85^, and combined with the *cdc25-22* allele via genetic cross. *S. pombe* strains were cultured in yeast extract medium supplemented with adenine, leucine, histidine and uracil to 0.15 g l^−1^ according to standard methods ^85^. Cells were maintained in exponential growth (2–10 *×* 10^6^ cells ml^−1^) for at least 24 h before all experiments. Serial dilution assays were performed across three independent biological replicates by spotting 4 *µ*l of serially diluted (10-fold) cultures onto agar plates at a starting density of 5 *×* 10^6^ cells ml^−1^ (Appendix Fig. 5a).

For substrate identification, cultures were arrested in G2 phase by shifting to the restrictive temperature (36 *◦*C) for 1.2 cell cycles (3 h 35 min for *ark1*^+^, 4 h for *ark1.as3*, matched to each strain’s doubling time) before release into mitosis by shifting to the permissive temperature (25 *◦*C), yielding closely matched mitotic entry kinetics (Appendix Fig. 5d) and baseline phosphorylation (Appendix Fig. 6a). 1-NmPP1 (10 *µ*M; 0.1% DMSO final) was added 35 min after release from G2, and protein samples were harvested at 0, 2, 5, 10 and 15 min for *ark1.as3* and 0, 5 and 15 min for *ark1*^+^ to capture rapid exponential phosphorylation loss relative to *ark1*^+^ controls (Appendix Fig. 5b,c), after confirming mitotic entry by binucleation and septation indices scored by DAPI and calcofluor microscopy (*n* = 118–225 heat-fixed cells per time point; Appendix Fig. 5d). Cultures were quenched by addition into 100% ice-cold TCA to a final concentration of 10% v/v TCA for >30 min. Cells were collected (3 min, 1,800*g*), washed with 1 ml ice-cold acetone, and dry pellets were frozen at *−*70 *◦*C. Pellets were washed twice in 500 *µ*l Beating Buffer (BB: 8 M urea, 50 mM ammonium bicarbonate, 5 mM EDTA, 1 mM phenylmethylsulfonyl fluoride (PMSF), 1*×* cOmplete EDTA-free protease inhibitor cocktail (Roche), 1*×* PhosSTOP phosphatase inhibitor cocktail (Roche)) before resuspension in 50 *µ*l BB with 1 ml of 0.4 mm acid-washed glass beads (Sigma). Cells were lysed by three cycles of mechanical beating at 4 *◦*C in a FastPrep120 (2 *×* 30 s at 5.5 m s^−1^, 1 *×* 45 s at 6.5 m s^−1^), and nucleic acids were digested by addition of 1:1 v/v 7 mM magnesium chloride, 0.02 U *µ*l^−1^ Benzonase (Merck) in water (37 *◦*C, 15 min). Lysates were clarified by centrifugation (15 min, 16,000*g* at 4 *◦*C) and protein concentration was determined using a Quick Start Bradford Protein Assay (Bio-Rad) with BSA as a standard.

For each time point, 200 *µ*g of protein lysate was reduced with 5 mM DTT (25 min, 56 *◦*C) and alkylated with 10 mM iodoacetamide (30 min, room temperature, in the dark) before quenching with 7.5 mM DTT. Samples were digested using on-bead SP3 methodology 86 with 50 mM HEPES (pH 8.5) instead of ammonium bicarbonate. Peptides were labelled with a TMTpro 18plex Isobaric Label Reagent Set (Thermo Fisher Scientific) according to the manufacturer’s instructions, quenched with hydroxylamine and mixed before drying by vacuum centrifugation. Peptides were acidified and desalted using Pierce Peptide Desalting Columns (Thermo Fisher Scientific), and sequential phosphopeptide enrichment was performed with a TiO_2_ phosphopeptide enrichment kit (Thermo Fisher Scientific) followed by an Fe-NTA phosphopeptide enrichment kit (Thermo Fisher Scientific). 10% of the Fe-NTA flow-through (proteome) was desalted and fractionated using a high-pH reversed-phase fractionation kit (Thermo Fisher Scientific) using the buffer series for TMT-labelled peptides. Samples were analysed using an Orbitrap Eclipse Tribrid mass spectrometer (Thermo Fisher Scientific) coupled to an UltiMate 3000 HPLC system, injected in technical duplicate over a 3 h gradient from a 75 *µ*m *×* 50 cm C18 column using MS2 HCD and MSAOTMS3 for phospho-enriched fractions and MS2 HCD and SPS-MS3 for proteome fractions.

Raw mass spectrometry data were processed using MaxQuant v2.6.7^87^ with default settings against the UniProt *S. pombe* reference proteome supplemented with *ark1.as3* and *cdc25-22* entries and variable Phospho(STY) on phospho-enriched fractions, and MaxQuant Phospho (STY)Sites.txt and ProteinGroups.txt outputs were annotated in Perseus v1.6.14.0^88^. TMT channels 1–8 were retained; common contaminants, reversed entries, rows with missing values and modified-peptide-only protein groups were removed, and intensities were normalised by median channel protein intensity. Single-multiplicity phosphosites with localisation probability *>* 0.9 were split into *ark1.as3* and *ark1*^+^ sets and normalised to their *t* = 0 intensities (Appendix Fig. 6a). Sites decreasing by *>* 50% in *ark1.as3* were fitted to a one-phase exponential decay, *y*(*t*) = (1 *− C*) exp(*−Kt*) + *C* (amplitude fixed at 1; *C, K ≥* 0; soft-L1 loss), calling putative hits at *R*^2^ *≥* 0.95 and 15-min fitted loss (1 *− C*)(1 *−* exp(*−*15*K*)) *≥* 2/3 (Appendix Fig. 6b). Signed dephosphorylation areas under *y* = 1 over 0, 5 and 15 min (trapezoid rule) were compared between measured *ark1*^+^ data and evaluated *ark1.as3* fits; putative hits with an *ark1*^+^ to *ark1.as3* area ratio more than 3 robust s.d. (1.4826 *×* MAD) below the putative-hit median (cutoff 0.30) were designated Ark1-specific and verified against matched proteome abundances (all detected except Sld3; Appendix Fig. 6c–e).

### Kinome-wide atlas and co-regulation

Whole-proteome Ser/Thr inference was executed across human and five additional model eukaryotes (*Mus musculus*, *Drosophila melanogaster*, *Caenorhabditis elegans*, *Saccharomyces cerevisiae* and *S. pombe*) to construct AFDB proteome-wide predictions (Fig. 4a; per-species site and kinase counts and provenance in Table 2). Concordance between ETD@10 and experimental phosphosite-localisation probability ^12^ was tested across *n* = 105, 908 human Ser/Thr sites using two-sided Spearman correlation and 45 equal-count bins (Fig. 4b).

**Appendix Fig. 5.**
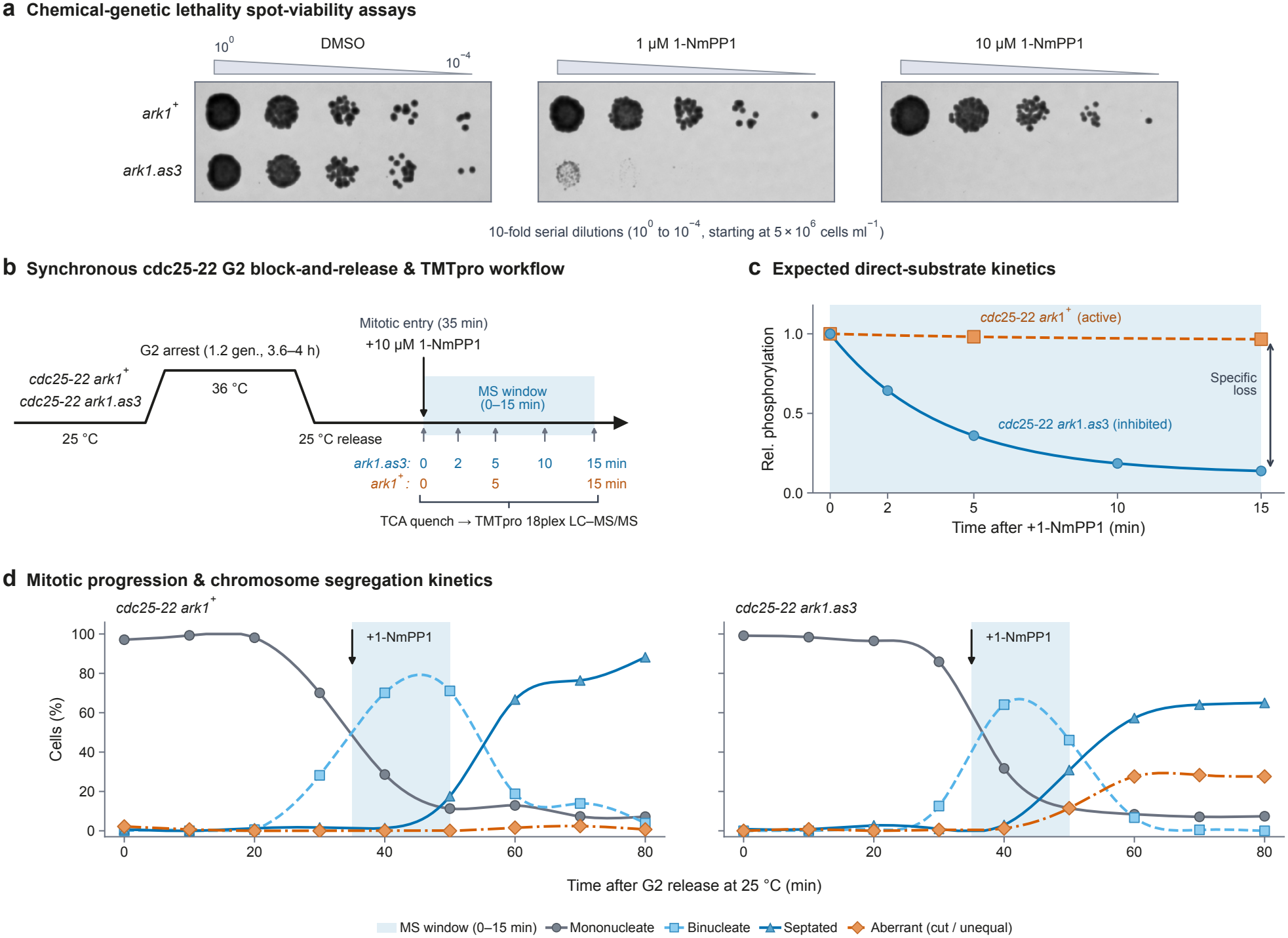
Chemical-genetic validation and synchronous mitotic inhibition of Aurora kinase Ark1 in *S. pombe*. a, Serial ten-fold dilution spot-viability assays confirm allele-specific inhibition of the analogue-sensitive *ark1.as3* strain (PN6299): treatment with the bulky ATP analogue 1-NmPP1 (1 *µ*M or 10 *µ*M, 3 days at 25 °C) abolishes *ark1.as3* growth while leaving wild-type *ark1*^+^ cells (PN1) unaffected (*n* = 3 independent biological replicates). **b,** Synchronous mitotic inhibition workflow designed to isolate direct substrates before secondary cell-cycle arrest develops. Temperature-sensitive *cdc25-22 ark1*^+^ (PN143) and *cdc25-22 ark1.as3* (PN6300) cultures are synchronised in late G2 at 36 °C, released into mitosis at 25 °C, treated with 10 *µ*M 1-NmPP1 at mitotic entry (35 min) and sampled over 0–15 min for quantitative TMTpro phosphoproteomics. **c,** Expected kinetic signature of direct Ark1 substrates across the 0–15 min window: acute Ark1.as3 inhibition triggers rapid exponential dephosphorylation by opposing phosphatases, whereas phosphorylation stays stable in active *ark1*^+^ controls. **d,** Nuclear division and septation kinetics after G2 release in *cdc25-22 ark1*^+^ (left) and *cdc25-22 ark1.as3* (right), quantified by DAPI and calcofluor microscopy (*n* = 118–225 cells per time point). Curves are from the *n* = 1 biological synchronisation time-course used for phosphoproteomics. Both strains traverse mitosis synchronously during the 0–15 min proteomics window, after which *ark1.as3* cells accumulate aberrant (*cut* and unequal) chromosome segregation, confirming effective *in vivo* Ark1 inactivation.

To map human co-regulation architecture without sequence, interaction or ontology inputs, calibrated probabilities across *n* = 22, 491 very-high-confidence human phosphosites (ETD@10 *≥* 2.75 across 7,679 unique proteins) were transformed into row-centred, *L*_2_-normalised kinase log-odds vectors, projected by randomised principal component analysis (PCA), partitioned into twelve co-regulation modules (C0–C11) by exact k-means (*n*_init_ = 20), canonically ordered by driving kinase families and visualised by UMAP. Cluster functional enrichment was evaluated at the unique-protein level against the very-high-confidence protein background using one-sided hypergeometric tests over UniProt Gene Ontology Biological Process (GO-BP) terms with Benjamini–Hochberg FDR adjustment (*q <* 0.05; Fig. 4c,d).

Combinatorial kinase coding was evaluated by ablating each site profile to its top-*k* kinases (with exact Rao–Blackwell tie-averaging at *k* = 1) and measuring cosine five-nearest-neighbour inter-protein recovery of specific GO-BP terms across *n* = 1, 500 query sites relative to 100,000 random inter-protein pairs (Fig. 4e). Retrospective blind function prediction across ten experimentally characterised human proteins spanning seven co-regulation clusters tested one-sided hypergeometric enrichment of unannotated specific GO-BP terms (482 terms, 25–800 proteins per term, excluding each query protein’s own UniProt annotations and ancestor/descendant/sibling terms) among the 50 nearest non-self, non-isoform proteins in 32-D PCA space (*n* = 7, 623 genes), controlling genome-wide false discovery rate at *<* 5% via two-stage Benjamini–Bogomolov adjustment ^89^ across all 7, 623 *×* 482 gene–term pairs and separately verifying robustness (*q <* 0.05) after collapsing paralogues and sequence homologues via HGNC stem grouping and exact 5-mer sequence-homology deduplication; for multi-site proteins, cluster tags and UMAP markers (Fig. 4c,f) correspond to the driver phosphosite contributing the most neighbour hits to the predicted term.

**Appendix Fig. 6.**
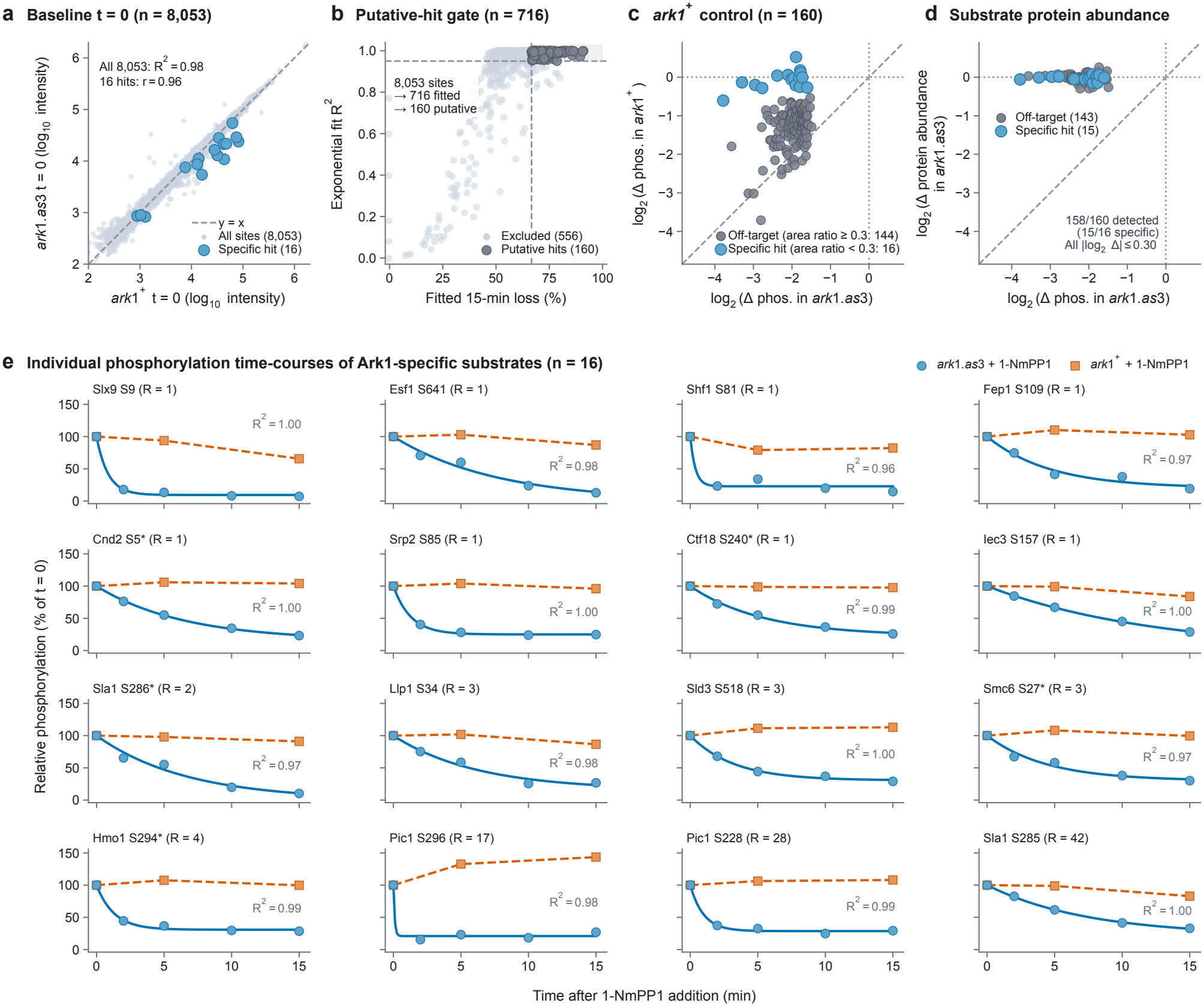
Isolation and validation of direct mitotic Ark1 substrates in *S. pombe*. a, Baseline phosphorylation before inhibitor addition (*t* = 0) is closely matched between *ark1.as3* (PN6300) and *ark1*+ (PN143) across all quantified single-site phosphopeptides (*n* = 8, 053; *R*^2^ = 0.98) and the 16 final Ark1 substrates (two-sided Pearson *r* = 0.96), indicating broadly comparable baseline phosphorylation across strains (two-sided *P <* 10*^−^*^300^ across all *n* = 8, 053 sites and *P* = 3.7*×*10*^−^*^9^ across the 16 Ark1 substrates). **b,** Among sites losing *>* 50% phosphorylation within 15 min of Ark1.as3 inhibition (*n* = 716), requiring tight one-phase exponential decay (*R*^2^ *≥* 0.95 and *≥* 2/3 fitted loss) selects *n* = 160 rapidly dephosphorylated candidates consistent with direct kinase dependence. **c,d,** Specificity and protein-level controls across these *n* = 160 candidates at 15 min distinguish bona fide Ark1 substrates from confounders. Comparing phosphorylation changes in *ark1*+ versus *ark1.as3* (**c**) removes 144 sites that also decline in wild-type cells (reflecting natural mitotic progression or off-target inhibitor effects), isolating 16 Ark1-specific sites stable in *ark1*+. Total protein abundance in *ark1.as3* (**d**; proteome reference *n* = 4, 089 proteins) remains stable across substrates (158/160 putative hits and 15/16 Ark1-specific substrates detected, excluding Sld3; all detected within *±*0.30 log2 fold change), confirming active dephosphorylation rather than protein degradation. **e,** Individual 0–15 min phosphorylation profiles for all 16 Ark1-specific sites in *ark1.as3* and *ark1*+ controls, ordered by zero-shot AFK rank (*R* of 109 *S. pombe* Ser/Thr kinases). Asterisks mark five previously annotated sites (PomBase or Koch et al. 39); 11 are newly identified mitotic substrates.

### Per-phosphosite kinase ranking problem

Let *S* denote a set of experimentally observed serine or threonine phosphorylation sites in a target organism, where each site *s* = (*p_s_, i_s_*) *∈ S* is specified by its full-length canonical substrate protein sequence *p_s_* of length *L_s_* and its canonical sequence position *i_s_ ∈ {*1*, . . . , L_s_}*, with unmodified acceptor residue *p_s_*[*i_s_*] *∈ {S, T }*. Let *K* = *{k*_1_*, . . . , k_K_}* denote the complete panel of *K* catalytically competent serine/threonine protein kinases in that organism (*K* = 372 in *Homo sapiens* and *K* = 109 in *Schizosaccharomyces pombe*). For each evaluated site *s*, let *K_s_*^+^ *⊂ K* denote the non-empty subset of experimentally validated kinases that phosphorylate *s*, hereafter termed cognate kinases (*|K_s_*^+^*| ≥* 1), with the remaining kinases in *K* forming the non-cognate candidate set.

**Appendix Fig. 7.**
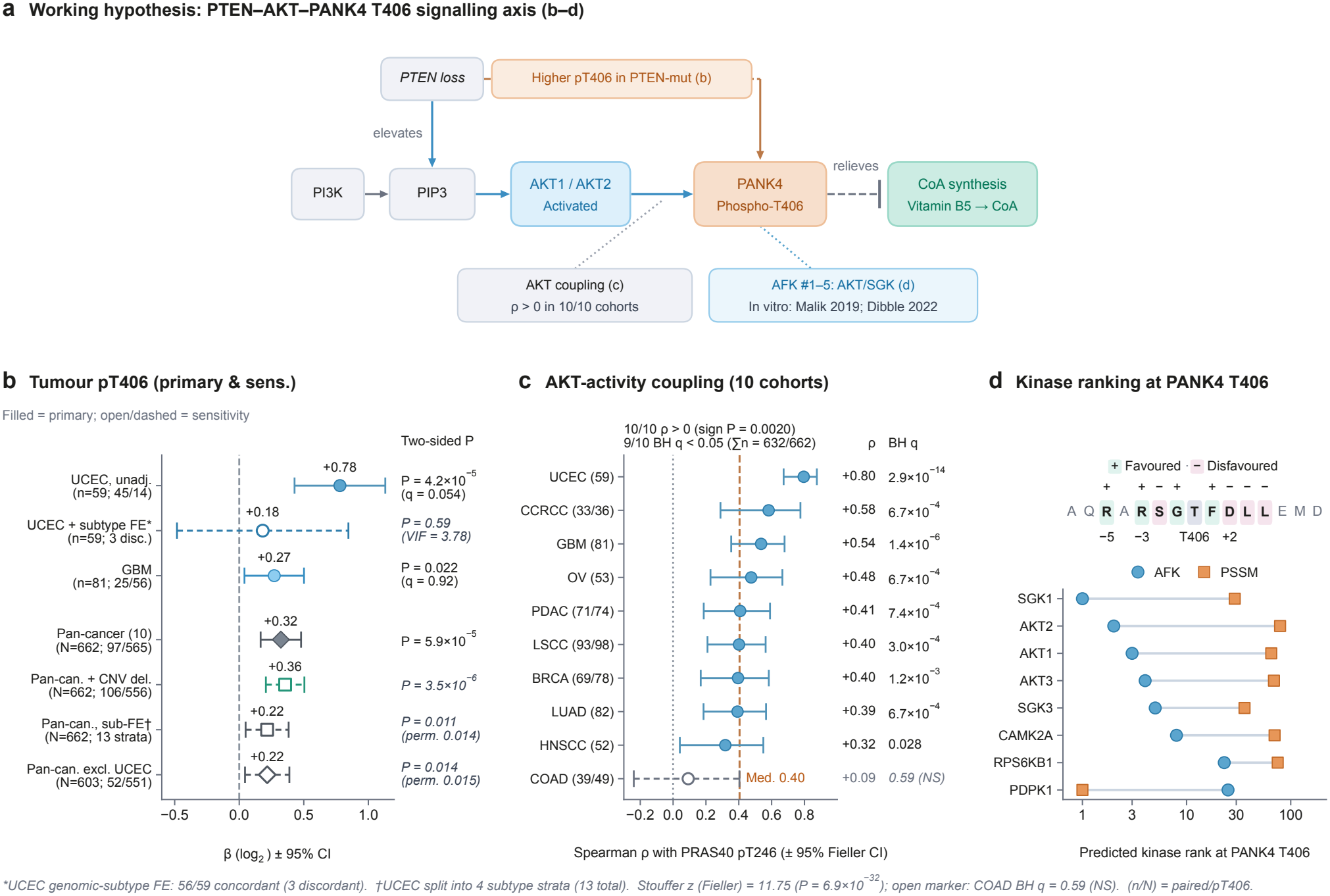
Agent-assisted discovery and CPTAC tumour validation of a *PTEN*–AKT–PANK4 T406 signalling axis. a, Working model integrating proteogenomic and kinase-ranking evidence (**b–d**) from an agent-assisted CPTAC screen. Somatic loss of the tumour suppressor *PTEN* activates PI3K–AKT signalling, driving phosphorylation of PANK4 at T406 (a site absent from AFK training and phosphorylated *in vitro* by AKT and SGK3 42), which relieves PANK4 suppression of *de novo* CoA synthesis 43. **b,** Somatic *PTEN* mutation associates with elevated PANK4 pT406 after adjusting for total PANK4 protein in endometrial carcinoma (UCEC; *n* = 59, *P* = 4.2 *×* 10*^−^*^5^), glioblastoma (GBM; *n* = 81, *P* = 0.022) and pooled across ten CPTAC cohorts (*n* = 662, *P* = 5.9 *×* 10*^−^*^5^; subtype-stratified *P* = 0.011; two-sided linear regression; sensitivity models in the Appendix). **c,** Protein-adjusted PANK4 pT406 tracks phosphorylation of the canonical AKT substrate PRAS40 (pT246) positively across all ten tumour cohorts (*n* = 632; two-sided Spearman *ρ*), reaching significance in nine cohorts (Benjamini–Hochberg *q <* 0.05) supporting *in vivo* AKT regulation (paired tumours with both pT406 and pT246 out of total pT406 tumours). **d,** Across the human kinome (*K* = 372), AFK ranks five of the six human AKT and SGK isoforms at ranks 1–5 at PANK4 T406 (ETD@10 = 3.51), well ahead of Kinase Library v1.2.0 PSSMs 2 (*K* = 311), which penalise disfavoured flanking residues; this example was selected partly on AFK and preliminary Kinase Library ranks. Error bars show 95% confidence intervals.

A predictor assigns a real-valued compatibility score *ψ*(*k, s*) *∈* R*∪{−∞}* to every candidate pair (*k, s*) *∈ K×S*; candidate kinases absent from an external catalogue receive *ψ*(*k, s*) = *−∞*. Because physiological phosphorylation networks allow many-to-one regulation and literature annotations are incomplete, discovery performance for site *s* is governed by the rank of its highest-scoring experimentally annotated cognate kinase relative to all candidate kinases in *K*. Under conservative worst-case tie-breaking, the 1-indexed rank *r*(*k, s*) *∈ {*1*, . . . , K}* of any candidate kinase *k ∈ K* at site *s* is

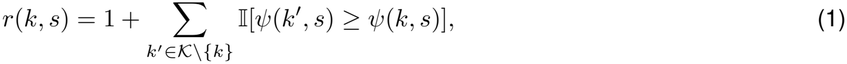

so that candidate kinases tied in score share the worst rank within the tied block (for example, assigning *−∞* to unprofiled kinases places them at *r* = *K*). The 1-indexed best true-kinase rank *r^∗^*(*s*) *∈ {*1*, . . . , K}* for site *s* is

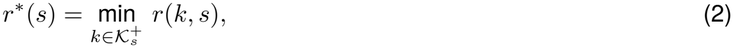

where *r^∗^*(*s*) = 1 indicates that a known cognate kinase strictly outscores every other candidate in *K*. This per-site ranking formulation addresses upstream kinase–substrate assignment at individual phosphosites rather than downstream phosphoproteomic kinase activity inference, which combines quantitative or differential phosphosite profiles with pre-specified kinase–substrate libraries to infer condition- or sample-level kinase regulation.

### Primary ranking and shortlist trust quantities

Across an evaluation set of *M* = *|S|* phosphosites, site-level summary metrics comprise the median true-kinase rank (MTKR), the average true-kinase rank (ATKR), and top-*m* retrieval accuracy (Acc@*m*):

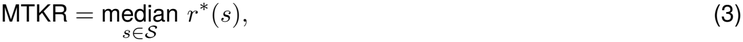

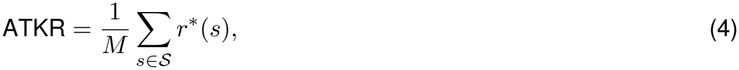

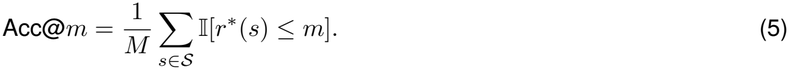

Let *P*^+^ = *{*(*k, s*) : *s ∈ S, k ∈ K*_s_^+^*}* denote all *N*_+_ = *|P*^+^*|* experimentally validated positive kinase–phosphosite pairs in the split (935 on the held-out human test split and 1,031 on the human validation split). The empirical cumulative recovery across positive pairs at rank offset *j ∈ {*0, 1*, . . . , m}* is

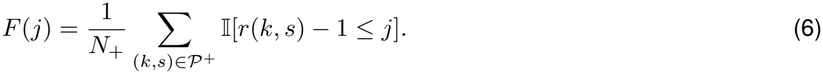

Integrating *F* (*j*) over *j ∈ {*0, 1*, . . . , m}* via the composite trapezoidal rule and normalising by the maximum area *m* defines the normalised area under the cumulative rank distribution (auCDF@*m ∈* [0, 1], evaluated at *m ∈ {*10, 25*}*):

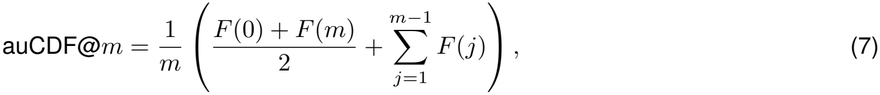

which assigns each positive pair (*k, s*) *∈ P*^+^ weight 1 at *r*(*k, s*) = 1, [*m −* (*r*(*k, s*) *−* 1) + 1/2]/*m* for 2 *≤ r*(*k, s*) *≤ m* + 1, and 0 for *r*(*k, s*) *> m* + 1.

For calibrated probabilistic inference, let the calibrated posterior probability that kinase *k* phosphorylates site *s* be

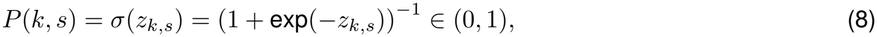

and let *k*_(1)_(*s*)*, k*_(2)_(*s*)*, . . . , k*_(_*_K_*_)_(*s*) denote the candidate kinases sorted in descending order of *P* (*k, s*), where shortlist index *j ∈ {*1*, . . . , K}* matches untied rank *r* = *j* so that *k*_(1)_(*s*) carries rank 1. By linearity of expectation over Bernoulli indicators, the expected number of true discoveries ETD@*m*(*s*) *∈* [0*, m*] within the top-*m* shortlist for site *s* is

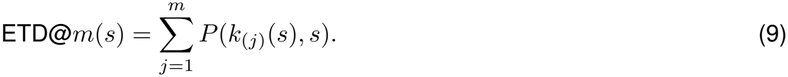

Setting *m* = 10 defines the phosphosite-level trust score ETD@10(*s*), which corresponds to an estimated shortlist false discovery rate of 1 *−* ETD@10(*s*)/10 without requiring ground-truth labels at test time ^58,59^. Formal symbols used in this Appendix are summarised in Table 3.

**Table 3.**
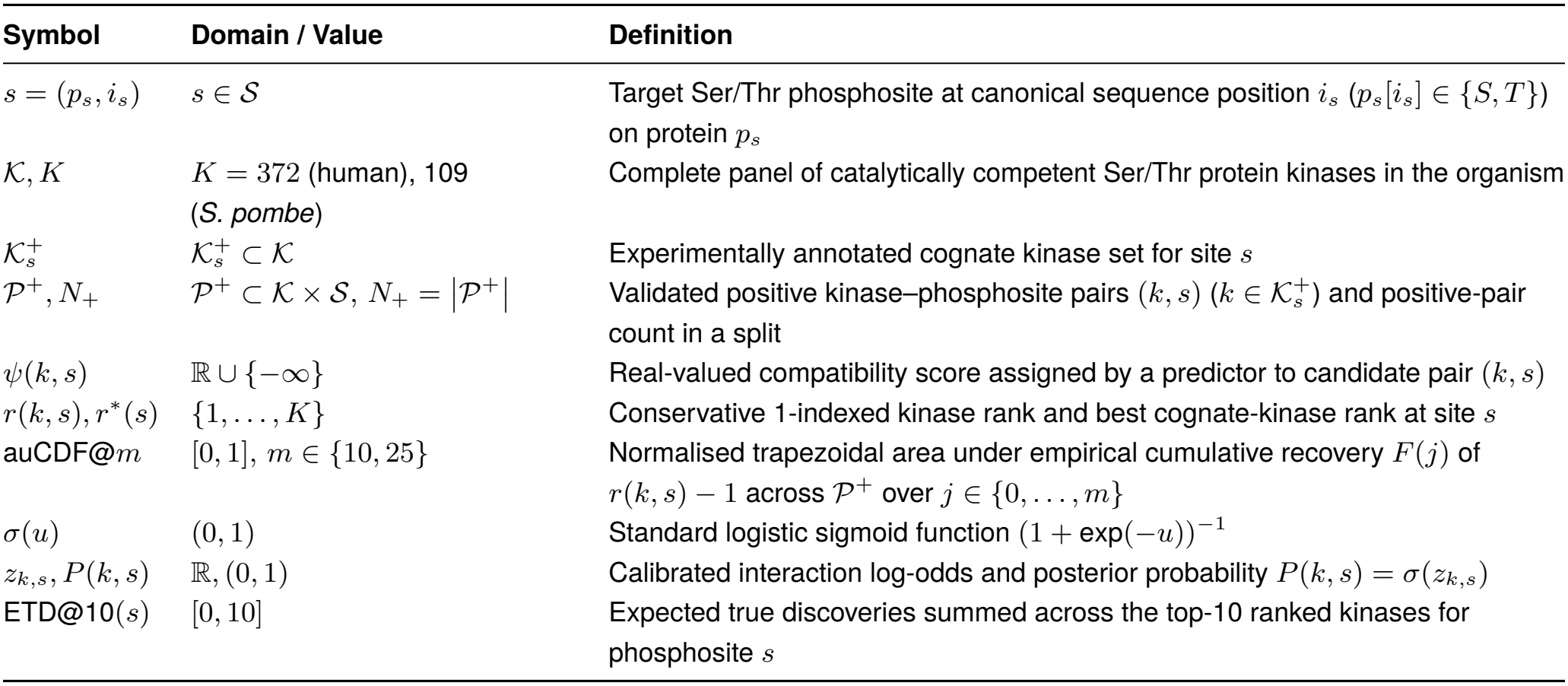
Summary of formal notation and symbols.

| **Symbol** | **Domain / Value** | **Definition** |
|---|---|---|
| *s* = (*p*<sub>*s*</sub>, *i*<sub>*s*</sub>) | *s* ∈ 𝒮 | Target Ser/Thr phosphosite at canonical sequence position *i*<sub>*s*</sub> (*p*<sub>*s*</sub>[*i*<sub>*s*</sub>] ∈ {*S*, *T*}) on protein *p*<sub>*s*</sub> |
| 𝒦, *K* | *K* = 372 (human), 109 (*S. pombe*) | Complete panel of catalytically competent Ser/Thr protein kinases in the organism |
| 𝒦<sub>*s*</sub><sup>+</sup> | 𝒦<sub>*s*</sub><sup>+</sup> ⊂ 𝒦 | Experimentally annotated cognate kinase set for site *s* |
| 𝒫<sup>+</sup>, *N*<sub>+</sub> | 𝒫<sup>+</sup> ⊂ 𝒦 × 𝒮, *N*<sub>+</sub> = \|𝒫<sup>+</sup>\| | Validated positive kinase–phosphosite pairs (*k*, *s*) (*k* ∈ 𝒦<sub>*s*</sub><sup>+</sup>) and positive-pair count in a split |
| *ψ*(*k*, *s*) | ℝ ∪ {−∞} | Real-valued compatibility score assigned by a predictor to candidate pair (*k*, *s*) |
| *r*(*k*, *s*), *r*<sup>\*</sup>(*s*) | {1, . . . , *K*} | Conservative 1-indexed kinase rank and best cognate-kinase rank at site *s* |
| auCDF@*m* | [0, 1], *m* ∈ {10, 25} | Normalised trapezoidal area under empirical cumulative recovery *F*(*j*) of *r*(*k*, *s*) − 1 across 𝒫<sup>+</sup> over *j* ∈ {0, . . . , *m*} |
| *σ*(*u*) | (0, 1) | Standard logistic sigmoid function (1 + exp(−*u*))<sup>−1</sup> |
| *z*<sub>*k*,*s*</sub>, *P*(*k*, *s*) | ℝ, (0, 1) | Calibrated interaction log-odds and posterior probability *P*(*k*, *s*) = *σ*(*z*<sub>*k*,*s*</sub>) |
| ETD@10(*s*) | [0, 10] | Expected true discoveries summed across the top-10 ranked kinases for phosphosite *s* |

### Resource availability

Proteome-wide serine/threonine kinase–substrate predictions, calibrated probabilities, rankings, kinome metadata and ETD@10 trust tiers across human and five model eukaryotes (548,045 phosphosites, 154,683,151 pairwise predictions and 1,303 catalytic kinases; Table 2) are incorporated into the EMBL-EBI AlphaFold Protein Structure Database (AFDB; https://alphafold.ebi.ac.uk/; CC BY-NC 4.0 for non-commercial use). Upstream phosphorylation catalogues (Ochoa et al. ^12^, Koenig et al. ^74^, GPS 6.0^31^, Sugiyama et al. ^32^, EPSD 2.0^13^, PomBase and the Kinase Library ^2^) and external tools, including Google DeepMind Science Skills for Antigravity ^76^ (https://github.com/google-deepmind/science-skills), the Kinase Library v1.2.0, KolossuS, DARKIN, ESM, MaxQuant v2.6.7 and Perseus v1.6.14.0, are publicly accessible via their respective repositories and publications. Complete methodological details, along with code and model weights, will be made available upon final peer-reviewed publication.

## Acknowledgements

We thank Žiga Avsec for initial project sponsorship and guidance; Adam Gayoso and Ali Cowen-Rivers for research discussions; Joshua Pan, Matteo Perino and Alexander Karollus for internal review and manuscript feedback; Kyle Taylor, Augustin Žídek, James Spencer, Jacob Kelly, Jean-Baptiste Lespiau and Sebastian Bodenstein for engineering support; and Sukhdeep Singh, Abi Ramanan, Uchechi Okereke, Francesca Pietra, Rebecca Cripps, Risha Patel, Elisa Wong, Adriana Fernandez Lara, Evie Gray and Alex Wilkins for programme, communications and collaborative support at Google DeepMind. We thank Jen Fleming, Sameer Velankar and the AlphaFold Database, PDBe and UniProt teams at EMBL-EBI for their partnership in hosting and incorporating AlphaFold Kinome predictions into AFDB, and Helen Flynn and the Mass Spectrometry and Proteomics Science Technology Platform at the Francis Crick Institute for experimental support and feedback.

We acknowledge the creators and curators of the GPS 6.0 (and primary resources within, including PhosphoSitePlus, Phospho.ELM, BioGRID and the published literature), Sugiyama et al., Ochoa et al., Koenig et al., EPSD 2.0, Kincore, KinBase and UniProtKB datasets and resources used in this study. Data used in this publication were generated by the National Cancer Institute Clinical Proteomic Tumor Analysis Consortium (CPTAC).

## Author contributions

S.B., M.Z., Y.A. and J.C. contributed equally to this work. Conceptualisation: S.B., M.Z., Y.A., D.H., P.N. and P.K. Methodology: S.B., M.Z., Y.A., J.C., A.M., N. Latysheva, J.A., S.N., Z.T. and J.J. Software: S.B., M.Z., Y.A., A.M., J.A., N. Leung, L.W., S.N., Z.T., A.C. and A.Ž. Data curation: S.B., M.Z., Y.A., A.M., N. Leung and L.W. Investigation: S.B., M.Z., Y.A., J.C., A.M., N. Latysheva, L.W. and Z.T. Formal analysis & Validation: S.B., M.Z., Y.A., J.C., A.M., N. Latysheva and Z.T. Project administration: C.T. Supervision: P.N. and P.K. Writing: S.B., M.Z., Y.A. and J.C., with input from all authors.

## Ethics statement

This study did not involve recruitment of human participants, collection of new human biological samples or experiments on vertebrate animals. Analyses of human proteogenomic, transcriptomic and phosphoproteomic datasets (including CPTAC Pan-Cancer v1.2, GTEx v8 and published human phosphoproteome catalogues cited in the Appendix and Resource availability) were secondary computational re-analyses of existing datasets. All new experimental validations were conducted exclusively in the unicellular fission yeast *Schizosaccharomyces pombe*.

